# One size does not fit all: Characterizing the effects of multi-echo and multiband imaging on corticostriatal responses to reward

**DOI:** 10.64898/2026.12.09.772760

**Authors:** David V. Smith, James B. Wyngaarden, Cooper Sharp, Logan Dowdle, Johanna Jarcho, Ingrid Olson, Ben Inglis, Paul S. Morgan, Chris Rorden, Dominic S. Fareri

**Affiliations:** Temple University, Philadelphia, PA, USA; Maastricht University, Maastricht, the Netherlands; University of California, Berkeley, Berkeley, CA, USA; University of Nottingham, School of Medicine, Nottingham, United Kingdom; University of South Carolina, Columbia, SC, USA; Adelphi University, Garden City, NY, USA

**Author notes:** Address for correspondence David V. Smith, Ph.D., Dominic S. Fareri, Ph.D.

**Keywords:** fMRI, multiband acceleration, multi-echo imaging, reward, ventral striatum

## Abstract

Multiband acceleration improves temporal sampling in fMRI, but higher acceleration may reduce sensitivity in subcortical reward regions. Multi-echo acquisition may offset those costs, although its benefits likely depend on acceleration, receiver hardware, anatomy, and analytic outcome. To quantify those dependencies, we compared six whole-brain 3-T sequences crossing three multiband factors (MB1, MB3, and MB6) with single- and four-echo acquisition in one cohort and additional protocols in another, totaling 64 participants. Increasing acceleration reduced temporal signal-to-noise ratio (tSNR), with the largest losses in the ventral striatum. Multi-echo acquisition partly offset those losses at MB1 and MB3, but the advantage narrowed at MB6 and varied across regions and receiver coils. Despite these differences in signal quality, ventral-striatal reward and fusiform face contrast estimates showed no significant sequence effects. Motor estimates were higher with four echoes, with and without inverse-variance weighting. Ventral-striatal and motor z-statistics also varied with acquisition. Within multi-echo data, motion was more strongly related to the incremental variance explained by TEDANA-derived nuisance regressors at MB6. Additional protocols showed no clear winner. MB3 balanced temporal sampling and ventral-striatal tSNR; MB6 incurred greater losses, while multi-echo benefits depended on coil. For whole-brain reward fMRI, one size does not fit all: our findings show when acquisition choices enhance or compromise data quality and scientific inference.

## 1. Introduction

Decades of cross species work has implicated corticostriatal circuits in reward-related processing. These circuits are centered on connections between the dorsal and ventral striatum with components of medial prefrontal cortex, dopaminergic midbrain nuclei and subcortical structures including the hippocampus and amygdala (Bartra et al., 2013; Berridge & Kringelbach, 2015; Haber & Knutson, 2010; Middleton & Strick, 2000; Robbins & Everitt, 1996). Human functional magnetic resonance imaging (fMRI) studies consistently report increases in BOLD activation within this circuit associated with both anticipation and consumption/experience of primary and secondary rewards, in studies of reward learning, and in processes involving social interactions and social decision making (Dennison et al., 2022; Smith et al., 2026).

One challenge with investigating reward system function is the fact that brain regions that lie in more ventral and medial portions of the brain are subject to poor coverage and susceptibility artifacts associated with signal loss. This is particularly true for regions close to the sinuses (e.g., ventromedial prefrontal cortex, orbitofrontal cortex, temporal pole, amygdala, ventral striatum) (Ojemann et al., 1997). Studies of orbitofrontal cortex (Deichmann et al., 2003) and amygdala (Merboldt et al., 2001) illustrate how adjusting slice orientation and echo time can reduce susceptibility-related signal loss. These adjustments involve different tradeoffs: changing slice orientation can redistribute susceptibility effects, whereas a shorter echo time may preserve signal in dropout-prone regions while reducing BOLD sensitivity elsewhere.

Thinner slices can reduce susceptibility-related signal dropout, but maintaining whole-brain coverage requires more slices and acquisition time (Bellgowan et al., 2006). Multiband acceleration addresses this timing constraint by exciting multiple slices simultaneously, allowing broader coverage or shorter repetition times while potentially increasing reconstruction-related noise at higher acceleration (Moeller et al., 2010). While multiband acquisition is thus advantageous, its benefits may not be uniform across the brain. Recent efforts exploring how multiband acceleration can impact reward-related responses have demonstrated potential negative effects. For example, Srirangarajan and colleagues (2021) report that during reward anticipation, multiband acceleration reduces effect sizes of ventral striatal reward-related activation due to decreased temporal signal to noise ratio (tSNR) in these sequences. An additional approach that may help mitigate signal loss is multi-echo imaging, which allows for the collection of imaging data at multiple echo times after excitation (Kundu et al., 2012; Posse et al., 1999). Optimal echo combination may improve signal quality, whereas TE-dependent denoising uses differences across echoes to identify non-BOLD components (DuPre et al., 2021). These effects may emerge more clearly in tSNR and uncertainty-sensitive statistics than in raw activation estimates (Kundu et al., 2012; Wang et al., 2026). Because collecting additional echoes lengthens TR, multiband acceleration offers a way to offset part of that cost. Whether the combination also mitigates adverse effects on corticostriatal reward signals remains unclear.

Here, we examined how multiband acceleration, echo scheme, and echo-time-dependent denoising influence temporal signal-to-noise ratio and task-evoked responses within corticostriatal reward circuitry. Rather than seeking a universally optimal sequence, we tested whether signal detection effects depended upon anatomical target, receiver hardware (i.e., head coil) and analytic pipeline. Participants completed an adapted version of a validated social reward-processing paradigm developed by our group (Fareri et al., 2012) during functional magnetic resonance imaging. We crossed three multiband acceleration factors (MB1, MB3, and MB6) with single- and four-echo acquisition, allowing us to compare six sequences with respect to signal quality, reward-related activation, and task-dependent functional connectivity. For the multi-echo acquisitions, we also compared a baseline general linear model containing the standard task and nuisance regressors with an otherwise identical model augmented by TEDANA-derived noise components. Because acquisition choices can affect signal stability, response magnitude, and statistical uncertainty differently, we organized the analyses around a hierarchy of outcomes rather than a single measure of performance. Temporal signal-to-noise ratio and raw ROI beta estimates served as the primary measures of signal quality and task-evoked magnitude, whereas z-statistics and inverse-variance-weighted models provided complementary tests of precision (Mumford & Nichols, 2009). Within the connectivity analyses, the physiological seed term served as the primary outcome, the reward-modulated PPI term was exploratory, and the TEDANA analyses tested whether the incremental variance explained by TEDANA-derived nuisance regressors depended on motion and acceleration.

## 2. Methods

### 2.1. Participants

We recruited 64 MRI participants across two acquisition cohorts. Recruitment targeted adults ages 18–70 and was conducted through the Temple University Psychology Department, social media advertisements, local flyers, and word of mouth. Participants were screened before data collection to rule out MRI contraindications. MRI participants received $25 per hour, plus a variable bonus based on randomly selected task outcomes; non-MRI participants serving as social partners received $15 per hour. Compensation was provided in cash or gift cards. All participants provided written informed consent in accordance with a protocol approved by the Institutional Review Board of Temple University.

The primary cohort comprised 50 participants recruited for the planned comparison of multiband acceleration and echo scheme. Of these participants, 28 were scanned with a 64-channel head coil and 22 with a 20-channel head coil. Inclusion in the primary analyses required six usable task runs. Nine participants did not provide complete usable data across all six runs. Three additional participants were excluded under the study’s behavioral criteria—no response on more than 25% of trials overall or more than 50% within a single run—or imaging criteria—mean framewise displacement greater than 0.5 mm or absolute head motion greater than 1.35 mm. These exclusions left 38 participants in the primary analytic sample (mean age = 25.4 years, SD = 7.8; 20 female and 18 male; 22 scanned with the 64-channel coil and 16 with the 20-channel coil). The denoising analyses used a broader sample of 43 participants (25 scanned with the 64-channel coil and 18 with the 20-channel coil), as described in Section 3.6.

A separate exploratory cohort comprised 14 additional participants recruited to compare modified acquisition protocols that varied multiband acceleration, echo count, in-plane acceleration, and flip angle. These participants were analyzed separately from the primary cohort, as described in the Exploratory Analyses section and Table 2.

### 2.2. Reward Processing Task

We administered a modified version of a reward-processing task used previously by our group (Fareri et al., 2012) in which participants performed a card-guessing task for shared monetary outcomes with different partners. In the present version, participants played some trials with a laboratory confederate who was portrayed as a past participant in the study, and other trials with the computer. Participants were told that their goal in the task was to guess the numerical value of a card as higher (6-9) or lower (1-4) than the number 5. A correct guess on a given trial was associated with a monetary gain of $10, while an incorrect guess was associated with a monetary loss of $5. On each trial of the task, participants were paired with either the laboratory confederate or the computer, and presented with an image of that partner above the card at the beginning of the trial so they knew with whom they were playing. We instructed participants that the outcomes of their guess on each trial would be split evenly between them and the partner indicated at the beginning of the trial.

We administered 6 runs of the task (Figure 1) corresponding to the different combinations of multiband acceleration and multiple-echo imaging (counterbalanced). Each run consisted of 54 trials, 27 per partner (confederate, computer). In total, participants played 324 trials of the task. Unbeknownst to participants, outcomes were predetermined and presented at a 50% reinforcement rate among non-neutral outcomes: participants experienced 11 reward outcomes, 11 loss outcomes and we included 5 neutral outcomes (i.e., no reward or loss; card value = 5) per partner, per run. Participants had a maximum of 2.5 seconds on each trial to indicate whether they thought the value of the card shown would be higher or lower than the number 5. Responses were entered using an MRI-compatible fiber optic response box. The delay before the 1s outcome included the unused portion of the response window and a jittered ISI (mean 1.7s). A jittered ITI separated all trials (1–4s, mean 2.46s).

**Figure 1.**
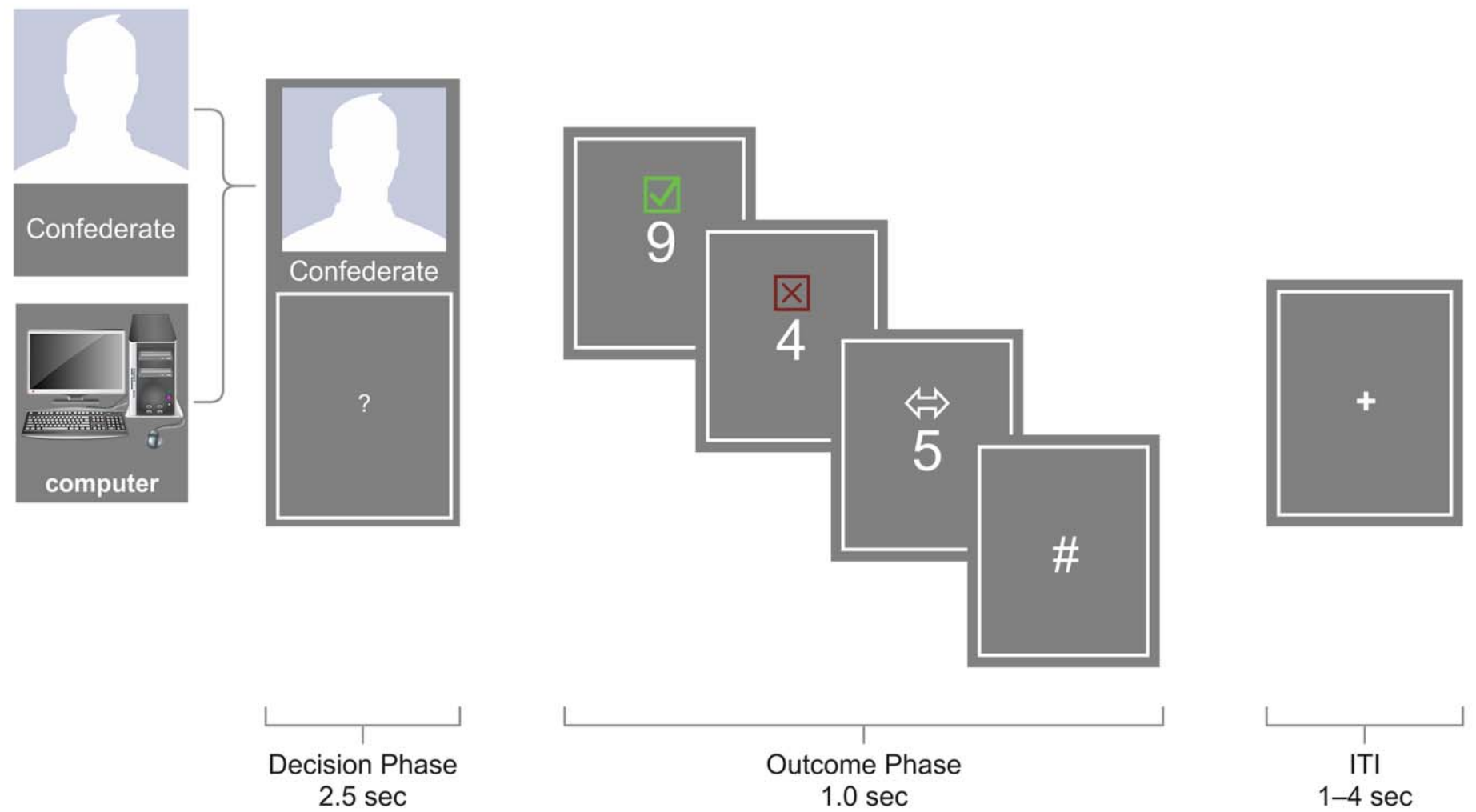
Reward-processing task design. On each trial, participants viewed a photo of their current partner—or the computer—above a face-down card, then had a fixed response window to guess whether the card’s value would be higher (6–9) or lower (1–4) than 5. Following the response, outcome feedback was presented indicating a correct/rewarded guess (green check), an incorrect guess resulting in a monetary loss (red X), or a neutral outcome (card value = 5, no gain or loss), before a jittered inter-trial interval. Monetary outcomes from each trial were split evenly between the participant and the partner shown at trial onset. Each of the six runs consisted of 54 trials (27 per partner), for 324 trials total across the session; unbeknownst to participants, outcomes were predetermined at a fixed reinforcement rate rather than contingent on task performance.

### 2.3. Neuroimaging Data Collection

Neuroimaging data were collected at the Temple University Brain Research and Imaging Center using a 3.0-T Siemens Prisma scanner. Functional images were acquired using the CMRR multiband T2*-weighted echo-planar imaging sequence (cmrr_mbep2d_bold), with slices oriented approximately parallel to the axial plane and acquired in an interleaved descending order. The primary acquisition protocol crossed three multiband acceleration factors—MB1, MB3, and MB6—with single- and four-echo acquisition, yielding six functional sequences. Sequence-specific parameters are reported in Table 1. A separate exploratory protocol compared six sequence configurations, including the MB3ME4 reference, that varied multiband acceleration, echo count, in-plane acceleration, and flip angle; these parameters are reported in Table 2. Across both protocols, the sequences were designed to provide whole-brain coverage extending through the cerebellum. The six sequences were presented in six counterbalanced orders generated using a cyclic Latin-square design, such that each sequence appeared once in each run position across orders.

**Table 1.** Acquisition parameters for the six primary BOLD sequences. All sequences used T2*-weighted EPI, an 80 × 80 in-plane matrix, 2.7 × 2.7-mm in-plane resolution, 2.7-mm slice thickness, 2.97-mm spacing between slice centers (10% gap), and phase encoding in the posterior-to-anterior direction.

| **Acquisition** | **MB** | **Echoes** | **TE (ms)** | **TR (ms)** | **In-plane accel.** | **Flip angle (°)** | **Matrix** | **Partial Fourier** |
|---|---|---|---|---|---|---|---|---|
| **MB1ME1** | 1 | 1 | 30.00 | 3390 | 1 (none) | 20 | 80 × 80 × 51 | 1 |
| **MB1ME4** | 1 | 4 | 13.80; 31.54; 49.28; 67.02 | 4710 | 2 | 20 | 80 × 80 × 50 | 7/8 |
| **MB3ME1** | 3 | 1 | 30.00 | 1150 | 1 (none) | 20 | 80 × 80 × 51 | 1 |
| **MB3ME4** | 3 | 4 | 13.80; 31.54; 49.28; 67.02 | 1615 | 2 | 20 | 80 × 80 × 51 | 7/8 |
| **MB6ME1** | 6 | 1 | 30.00 | 626 | 1 (none) | 20 | 80 × 80 × 54 | 1 |
| **MB6ME4** | 6 | 4 | 14.00; 32.10; 50.20; 68.30 | 878 | 2 | 20 | 80 × 80 × 54 | 7/8 |

**Table 2.**
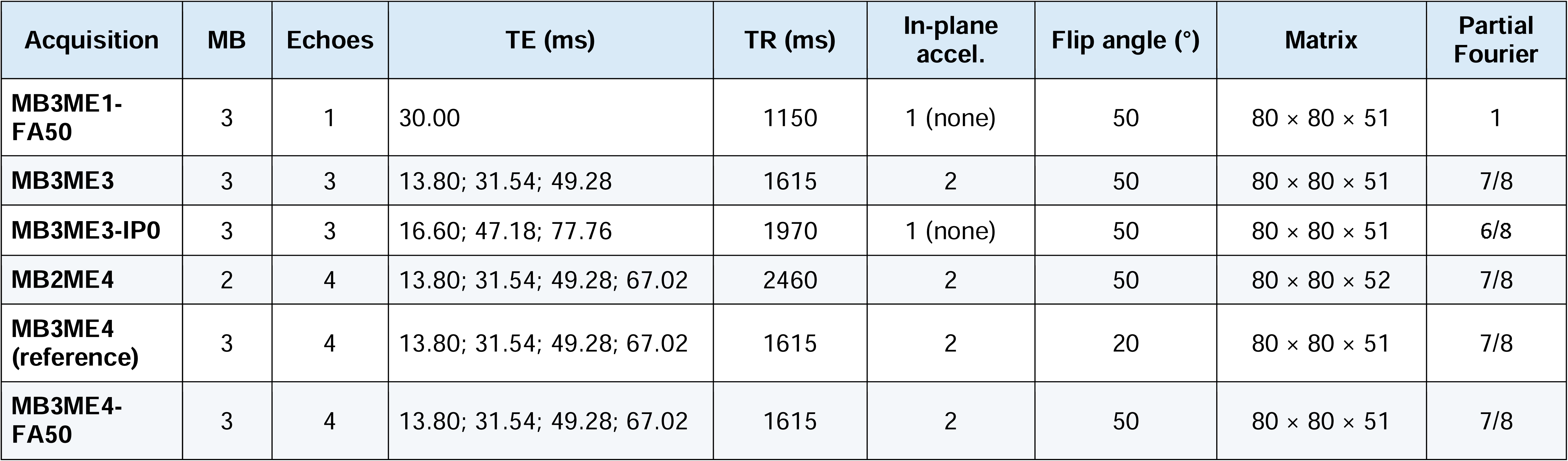
Acquisition parameters for the exploratory protocol comparison. All sequences used T2*-weighted EPI, an 80 × 80 in-plane matrix, 2.7 × 2.7-mm in-plane resolution, 2.7-mm slice thickness, 2.97-mm spacing between slice centers (10% gap), and phase encoding in the posterior-to-anterior direction. MB3ME4 was the 20° reference condition from the primary protocol; the remaining exploratory sequences used a 50° flip angle.

| **Acquisition** | **MB** | **Echoes** | **TE (ms)** | **TR (ms)** | **In-plane accel.** | **Flip angle (°)** | **Matrix** | **Partial Fourier** |
|---|---|---|---|---|---|---|---|---|
| **MB3ME1-FA50** | 3 | 1 | 30.00 | 1150 | 1 (none) | 50 | 80 × 80 × 51 | 1 |
| **MB3ME3** | 3 | 3 | 13.80; 31.54; 49.28 | 1615 | 2 | 50 | 80 × 80 × 51 | 7/8 |
| **MB3ME3-IP0** | 3 | 3 | 16.60; 47.18; 77.76 | 1970 | 1 (none) | 50 | 80 × 80 × 51 | 6/8 |
| **MB2ME4** | 2 | 4 | 13.80; 31.54; 49.28; 67.02 | 2460 | 2 | 50 | 80 × 80 × 52 | 7/8 |
| **MB3ME4 (reference)** | 3 | 4 | 13.80; 31.54; 49.28; 67.02 | 1615 | 2 | 20 | 80 × 80 × 51 | 7/8 |
| **MB3ME4-FA50** | 3 | 4 | 13.80; 31.54; 49.28; 67.02 | 1615 | 2 | 50 | 80 × 80 × 51 | 7/8 |

Each imaging session also included a high-resolution sagittal T1-weighted structural acquisition (TR = 2.4 s, TE ≈ 2.17 ms, 224 × 224 in-plane matrix, nominal 1-mm isotropic resolution, flip angle = 8°) and a conventional dual-echo gradient-echo B0 field map (TR = 645 ms, TE1 = 4.92 ms, TE2 = 7.38 ms, 80 × 80 or 86 × 86 reconstructed in-plane matrix, 2.7-mm slice thickness, 10% interslice gap, 54 slices, flip angle = 60°). Accelerated acquisitions using MB3 or MB6 also included a single-band reference image.

The primary protocol was implemented using both 64-channel and 20-channel head coils. The primary sequence-comparison models therefore included head coil as a between-participant factor, and effects involving head coil were interpreted as exploratory.

### 2.4. Neuroimaging Data Preprocessing

Before further processing, structural and functional data were converted to Brain Imaging Data Structure format (Gorgolewski et al., 2016; Poldrack et al., 2024) using HeuDiConv version 1.1.0 (Halchenko et al., 2024). Susceptibility-distortion correction used acquisition-linked B0 field maps. For each multi-echo acquisition, a static field map was generated from the corresponding magnitude and phase images using the Multi-Echo DIstortion Correction procedure implemented in Warpkit (Van et al., 2026), as described in the Supplementary Methods. The corresponding MEDIC-derived fieldmap was also used for a single-echo acquisition collected immediately afterward; single-echo acquisitions without a corresponding MEDIC-derived map used conventional dual-echo gradient-echo field maps. Data were then preprocessed using fMRIPrep version 24.1.1 (Esteban et al., 2019), including anatomical intensity correction and skull stripping, slice-timing and motion correction, fieldmap-based susceptibility-distortion correction, functional-to-anatomical registration, and spatial normalization to MNI152NLin6Asym space. For multi-echo runs, head-motion estimation used a reference volume generated from the shortest echo. Full fMRIPrep and TEDANA procedures are reported in the Supplementary Methods. Following fMRIPrep—and TEDANA for multi-echo acquisitions—functional data used in the task models were smoothed to a common target of 5-mm full width at half maximum using AFNI’s 3dBlurToFWHM and grand-mean intensity normalized in FSL using a single multiplicative factor per run (target 10,000). FEAT added 4-mm smoothing only for motor and face models. Activation betas are globally normalized contrasts of parameter estimates (COPEs). Local percent signal change also depends on baseline intensity and the reference response. Because tSNR is invariant to uniform multiplicative scaling, we averaged voxelwise tSNR (temporal mean/SD) within the functional mask using unsmoothed data and within ROIs using the 5-mm target series.

### 2.5. Neuroimaging Analyses

#### 2.5.1. Lower-level Analyses

We used FSL (version 6.0.3) to conduct our neuroimaging analyses. These analyses utilized a general linear model (GLM) with local autocorrelation correction (Woolrich et al., 2001). In model 1, we modeled task-related activation using 12 task regressors. Four regressors modeled the decision phase, with separate regressors for left- and right-hand responses in the computer and social conditions and durations equal to the response time on each trial. Six regressors modeled outcome-related activation (duration = 1 s), with separate regressors for reward, neutral, and punishment outcomes in the computer and social conditions. Two additional regressors modeled missed decisions and missed feedback. Each regressor was convolved with FSL’s canonical double-gamma hemodynamic response function. For ventral striatum, contrast 13 summed reward > punishment across partners. Models 2 and 3 collapsed decision regressors by hand and partner, respectively, retaining all other regressors. Contrast 3 tested left > right (model 2) or face > computer (model 3).

Next, we examined task-dependent connectivity using psychophysiological interaction (PPI) analysis (Friston et al., 1997), an approach shown in meta-analyses to identify consistent and anatomically specific connectivity patterns (Di et al., 2017; Smith & Delgado, 2017; Smith et al., 2016). For this analysis, we used the ventral striatum (VS) as the seed region. The VS time series was multiplied with each of the 12 task regressors, yielding 12 interaction terms. The 12 task regressors, physiological seed time series, and 12 interaction regressors were entered into the model, yielding 25 task/PPI regressors before the addition of nuisance regressors.

In both activation and connectivity models, we included a common set of confound regressors to reduce the influence of non-neural signal fluctuations. These included six motion parameters (three translations and three rotations), the first six aCompCor components, non-steady-state volumes, and framewise displacement, all derived from the output of fMRIPrep. A high-pass filter was applied using discrete cosine basis functions with a cutoff of 128 seconds. For exploratory analyses using multi-echo data, we also included confounds identified by TEDANA, specifically those components classified as noise through independent component analysis and TE-dependence modeling. This expanded set of confounds was used to improve denoising beyond standard anatomical and motion-based corrections.

#### 2.5.2. Higher-level Analyses

Group-level analyses to define the functional activation ROIs were conducted using FLAME (FMRIB’s Local Analysis of Mixed Effects) in FSL. These models were used to identify task-sensitive regions across 40 participants, including all 38 in the primary analysis, with results thresholded using a cluster-forming threshold of Z > 3.1 and corrected at the cluster level (p < 0.05) using Gaussian Random Field Theory. These group-level results were used to define task-based functional regions of interest (ROIs) for follow-up analyses. Because the defining task contrasts were pooled across acquisition conditions, ROI selection was independent of the sequence effects tested in the follow-up models. This approach reduced the total number of comparisons for our key contrasts of interest. ROI outcomes comprised tSNR and unweighted task-contrast estimates, with complementary analyses using z-statistics and inverse-variance weighting. Primary ROI models included multiband factor, echo scheme, coil, all interactions, post-smoothing mean smoothness and a participant random intercept.

We also conducted a complementary set of exploratory whole-brain analyses using AFNI’s 3dLMEr (Chen et al., 2013), which enables voxelwise linear mixed-effects modeling with crossed random effects. These models included multi-echo (ME: ME1 vs. ME4) and multiband acceleration (MB: MB1, MB3, MB6) as within-subject factors, and head coil (HC: 20-channel vs. 64-channel) as a between-subject factor. Subject identity was modeled as a random intercept. Each model tested seven omnibus effects: three main effects, three two-way interactions, and one three-way interaction. To control family-wise error across these seven effects within each voxelwise model, the analysis specified a Bonferroni-adjusted cluster-level threshold of α=.05/7=.00714. Separate models were applied to (1) reward > punishment activation maps, (2) the physiological VS-seed term, and (3) reward > punishment PPI maps. Before final exclusions reduced the primary ROI sample to 38, we analyzed first-level z-statistic maps from 40 participants (240 runs) in the two exploratory connectivity models. The correction procedure specified model-specific cluster thresholds using 3dClustSim and spatial autocorrelation estimates from 3dFWHMx. For the physiological seed term, 3dClusterize applied a voxelwise threshold of p < .05 (bisided) and a minimum of 78 face-connected voxels (NN1) (Cox et al., 2017). To quantify the benefit of echo-time-dependent denoising, we calculated participant-level maps reflecting the change in model fit after the addition of TEDANA-derived confounds (ΔR²). ROI-level ΔR² values were analyzed using correlations with mean framewise displacement. For whole-brain ΔR² maps, the protocol specified FSL randomise with 10,000 permutations and threshold-free cluster enhancement. We present these exploratory maps descriptively, without a claim of corrected significance.

## 3. Results

We first characterized sequence-related differences in spatial smoothness and tSNR, then tested whether those differences extended to activation, connectivity, denoising efficacy, and the exploratory protocol comparison.

### 3.1. Identification of Regions of Interest

To compare sequence effects across regions engaged by distinct task components, we defined three functional regions of interest (ROIs) from data pooled across 40 participants and both head coils. The reward > loss contrast identified bilateral ventral striatum (VS; Figure 2a), the face > computer contrast during the decision phase identified right fusiform face area (FFA; Figure 2b), and the contrast between left- and right-hand responses identified bilateral motor cortex (Figure 2c). Because we had no hypotheses regarding motor lateralization, we averaged contralateral > ipsilateral responses across hemispheres, using model 2 contrast 3 in right motor cortex and reversing its sign in left motor cortex. These ROIs provided task-relevant targets for assessing sequence effects on reward, face, and motor responses.

**Figure 2.**
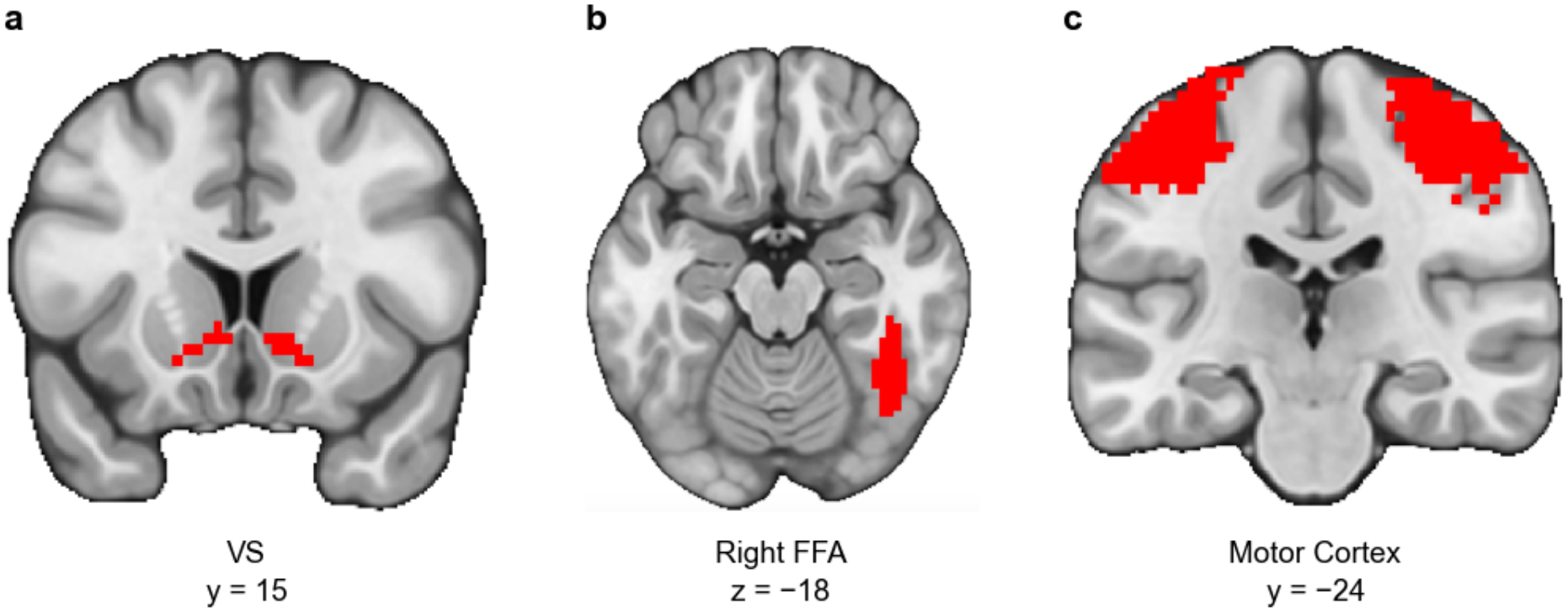
Regions of interest. Coronal/axial slices showing the three functional ROIs used in subsequent analyses, defined from data pooled across 40 participants and both head coils. (a) Bilateral ventral striatum (VS), identified from the reward > loss contrast (y = 15). (b) Right fusiform face area (FFA), identified from the face > computer contrast during the decision phase (z = −18). (c) Bilateral motor cortex, identified from the contrast between left- and right-hand responses; contralateral > ipsilateral response estimates were averaged across hemispheres because no lateralization hypothesis was tested (y = −24). ROI masks are overlaid in red on the group-average anatomical template; slice coordinates are in MNI space.

### 3.2. Assessing Differences in Smoothness Across Sequences

Because intrinsic spatial smoothness can influence tSNR and statistical sensitivity, we first asked whether smoothness differed across the six acquisition sequences. We modeled mean smoothness from 3dFWHMx as a function of head coil (20- versus 64-channel), multiband factor (MB1, MB3, MB6), and echo scheme (single versus four echoes), with a random intercept for participant. Before additional smoothing, raw smoothness varied strongly across echo schemes (F(1, 180.0) = 2389.24, p < .001, partial η² = .930) and multiband factors (F(2, 180.0) = 223.35, p < .001, partial η² = .713), with substantially greater smoothness for multi-echo acquisitions (Figure 3, panels a–b). A smaller main effect of head coil (F(1, 36.0) = 5.41, p = .026, partial η² = .131) and a Head Coil × Multi-echo interaction (F(1, 180.0) = 13.12, p < .001, partial η² = .068) indicated that the echo-related difference in smoothness also varied by coil. By contrast, neither the Multiband × Multi-echo interaction (F(2, 180.0) = 1.59, p = .206) nor the three-way interaction (F(2, 180.0) = 0.15, p = .863) was significant. Thus, the raw acquisitions entered downstream comparisons with substantial sequence-dependent differences in spatial smoothness.

**Figure 3.**
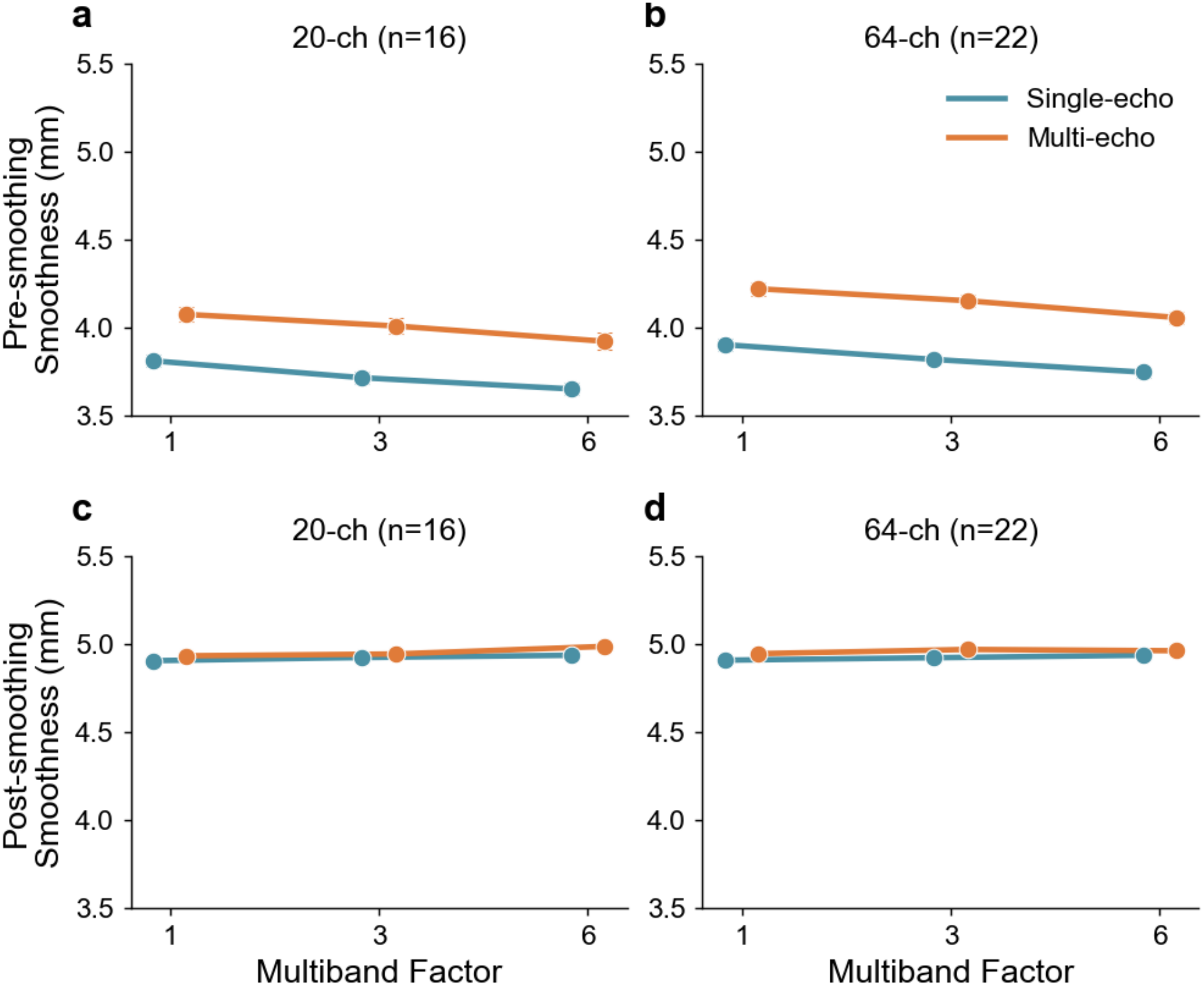
Spatial smoothness across acquisition sequences. Estimated marginal means (± SE) of image smoothness (FWHM, mm) as a function of multiband factor (1, 3, 6), echo scheme (single-echo, teal; multi-echo, orange), and head coil (20-channel, n = 16; 64-channel, n = 22). (a, b) Smoothness in the raw, unsmoothed acquisitions differed substantially by echo scheme and multiband factor, with multi-echo acquisitions showing greater intrinsic smoothness in both coils. (c, d) After additional spatial smoothing was applied to equate images across sequences, residual differences were markedly reduced (though not fully eliminated); a Head Coil × Multiband × Multi-echo interaction indicated that the 64-channel coil retained a modestly larger multi-echo advantage at lower multiband factors than the 20-channel coil. Because smoothness was not fully equated, mean smoothness was included as a covariate in subsequent tSNR and activation models. Error bars denote ±1 standard error of the estimated marginal mean.

To reduce these baseline differences, we applied additional smoothing and re-ran the ANOVA. The main effects of multi-echo (F(1, 180.0) = 92.19, p < .001, partial η² = .339) and multiband factor (F(2, 180.0) = 26.42, p < .001, partial η² = .227) on smoothness remained significant, but both were markedly smaller than in the raw data. After smoothing, residual differences also varied jointly with head coil and multiband factor, as reflected by a Head Coil × Multiband interaction (F(2, 180.0) = 4.33, p = .015, partial η² = .046) and a Head Coil × Multiband × Multi-echo interaction (F(2, 180.0) = 4.36, p = .014, partial η² = .046; Figure 3, panels c–d). Descriptively, the 64-channel coil retained a slightly larger multi-echo smoothness advantage after additional smoothing, particularly at lower multiband factors, whereas the 20-channel coil showed more uniform convergence between echo conditions (Figure 3, panels c–d). Although these residual effects were modest relative to the original multi-echo difference, they showed that additional smoothing did not fully eliminate sequence-dependent variation. We therefore included mean smoothness as a covariate in the subsequent tSNR and activation models.

### 3.3. Sequence Effects on Temporal Signal-to-Noise Ratio

Having characterized differences in spatial smoothness between sequences, we next asked how the acquisition parameters affected overall temporal signal quality. We modeled mean whole-brain tSNR from unsmoothed, minimally preprocessed data as a function of head coil, multiband factor, and echo scheme, with mean smoothness as a covariate and participant as a random intercept. The benefit of multi-echo acquisition on tSNR depended jointly on acceleration and head coil, as indicated by a significant Head Coil × Multiband × Multi-echo interaction (F(2, 179.40) = 4.42, p = .013, partial η² = .047). Descriptively, multi-echo acquisition increased tSNR at MB1 and MB3 for both coils, whereas the difference narrowed at MB6 and reversed for the 20-channel coil (Figure 4). This conditional benefit was accompanied by Head Coil × Multiband (F(2, 179.40) = 21.53, p < .001, partial η² = .194), Head Coil × Multi-echo (F(1, 179.08) = 6.22, p = .014, partial η² = .034), and Multiband × Multi-echo interactions (F(2, 179.07) = 45.35, p < .001, partial η² = .336). Across conditions, tSNR also varied with head coil (F(1, 35.99) = 45.39, p < .001, partial η² = .558), multiband factor (F(2, 180.75) = 112.59, p < .001, partial η² = .555), and echo scheme (F(1, 184.11) = 53.80, p < .001, partial η² = .226), whereas there was no effect of smoothness (F(1, 193.76) = 0.80, p = .372). Together, these results show that higher acceleration reduced whole-brain tSNR, more so with the 20-channel coil, and that the multi-echo benefit was concentrated at lower acceleration rather than uniform across sequences.

**Figure 4.**
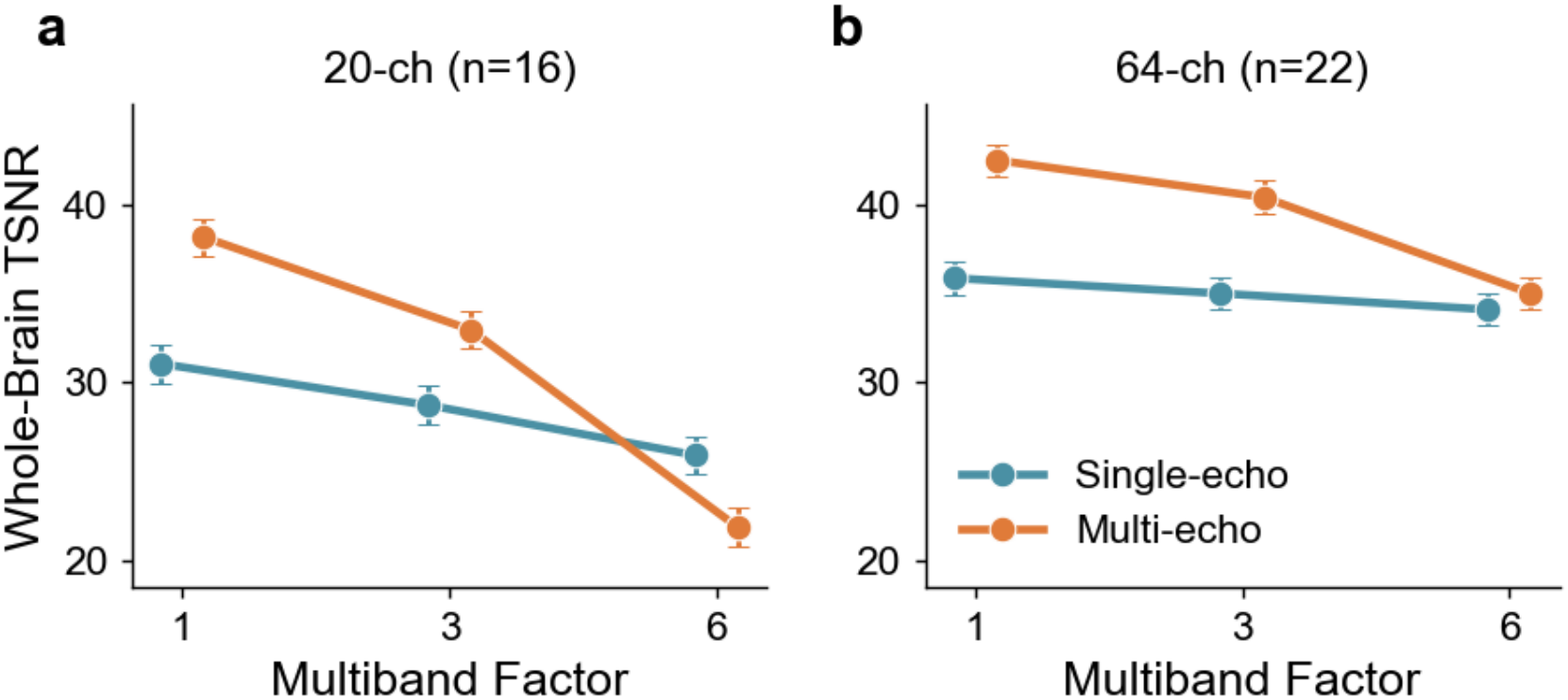
Whole-brain temporal signal-to-noise ratio (tSNR). Estimated marginal means (± SE) of mean whole-brain tSNR as a function of multiband factor and echo scheme (single-echo, teal; multi-echo, orange). (a) 20-channel coil (n = 16). (b) 64-channel coil (n = 22). Multi-echo acquisition increased tSNR at low-to-moderate multiband factors (MB1, MB3) for both coils, but the benefit narrowed at MB6 and reversed for the 20-channel coil, reflected in a significant Head Coil × Multiband × Multi-echo interaction. Models included mean smoothness as a covariate.

To determine whether the whole-brain pattern generalized across regions, we repeated the tSNR analyses in the VS, right FFA, and motor cortex and then fit a combined model that included ROI as a factor. Sequence effects differed by region, as reflected by Multiband × ROI (F(4, 610.98) = 6.90, p < .001, partial η² = .043), Multi-echo × ROI (F(2, 610.98) = 21.18, p < .001, partial η² = .065), and Multiband × Multi-echo × ROI interactions (F(4, 610.98) = 4.54, p = .001, partial η² = .029). The pattern was strongest in the VS, where tSNR fell sharply as acceleration increased (multiband main effect: F(2, 180.21) = 140.75, p < .001, partial η² = .610), and multi-echo acquisition increased tSNR overall (F(1, 182.54) = 29.72, p < .001, partial η² = .140). As in the whole-brain analysis, however, this multi-echo advantage was concentrated at lower multiband factors and diminished at MB6 (Multiband × Multi-echo: F(2, 179.05) = 118.55, p < .001, partial η² = .570), with the size of that interaction differing further by head coil (Head Coil × Multiband × Multi-echo: F(2, 179.28) = 9.13, p < .001, partial η² = .092).

Motor cortex showed the same qualitative shape—a multi-echo benefit that weakened at higher acceleration—but the effects were smaller (Multiband × Multi-echo: F(2, 179.00) = 11.54, p < .001, partial η² = .114; multi-echo main effect: F(1, 184.86) = 6.35, p = .013, partial η² = .033), and the three-way interaction did not reach significance (F(2, 179.38) = 2.66, p = .073). In the right FFA, multi-echo acquisition did not change tSNR on average (F(1, 183.86) = 0.76, p = .384), but its effect still depended on acceleration (Multiband × Multi-echo: F(2, 178.94) = 19.27, p < .001, partial η² = .177). Thus, although acquisition affected tSNR in every region, sensitivity to sequence—reflecting both the loss of tSNR at higher acceleration and the conditional multi-echo benefit—was greatest in the ventral striatum (Figure 5).

**Figure 5.**
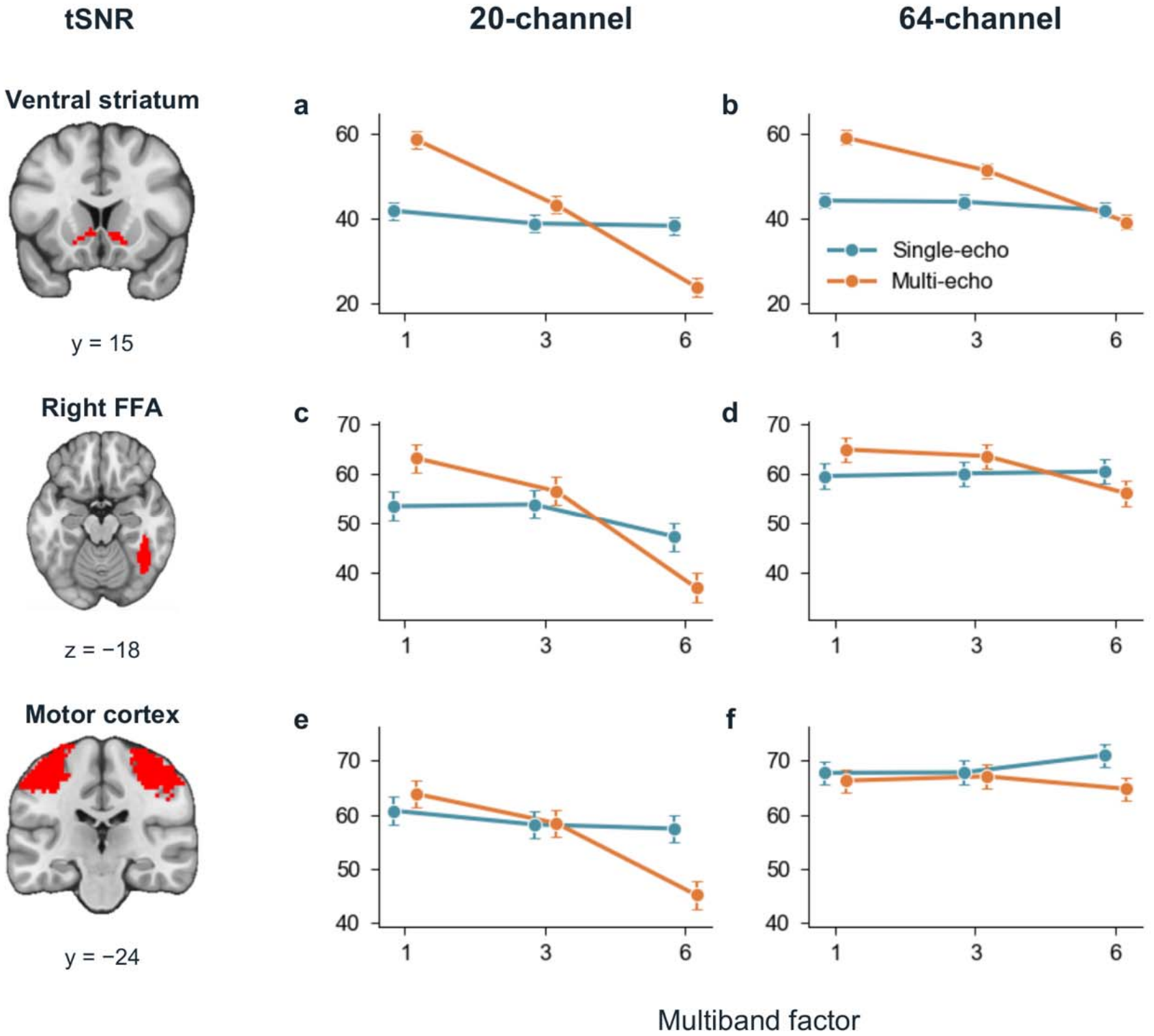
Temporal signal-to-noise ratio (tSNR) by region of interest. Estimated marginal means (± SE) of tSNR within each functional ROI (brain insets at left; see Figure 2 for definitions/coordinates), as a function of multiband factor, echo scheme, and head coil (20-channel, n = 16, left column; 64-channel, n = 22, right column). (a, b) Ventral striatum. (c, d) Right FFA. (e, f) Motor cortex. Sequence sensitivity was greatest in the ventral striatum, where tSNR fell sharply with acceleration and multi-echo acquisition provided the largest (though acceleration-dependent) benefit; motor cortex showed a smaller overall multi-echo benefit, while right FFA showed no overall multi-echo benefit despite a comparable acceleration-dependent interaction. Models included mean smoothness as a covariate.

### 3.4. Sequence Effects on Activation Estimates

Having observed substantial sequence effects on signal quality, we next asked whether those effects translated into differences in task-evoked activation magnitude. We modeled unweighted contrast estimates (beta images) within each task-defined ROI, again including smoothness as a covariate; complementary z-statistic and inverse-variance weighted analyses are reported in the Supplementary Information (Supplementary Figure S1). Within the VS, reward-related beta estimates showed no significant effects of head coil, multiband factor, echo scheme, or their interactions (all Fs ≤ 2.68, all ps ≥ .103; Figure 6 panels a–b). Within the right FFA, face-related beta estimates likewise showed no significant sequence effects (all Fs ≤ 1.52, all ps ≥ .222). Thus, the large sequence effects on tSNR were not accompanied by significant changes in activation magnitude in these reward- and face-responsive regions. The inverse-variance-weighted models reproduced this null pattern in both regions, whereas ventral-striatal z-statistics did show sequence dependence, with main effects of multiband factor and echo scheme and a Multiband × Multi-echo interaction (Supplementary Figure S1); this dissociation indicates that acquisition affected the precision of these estimates more than their magnitude.

**Figure 6.**
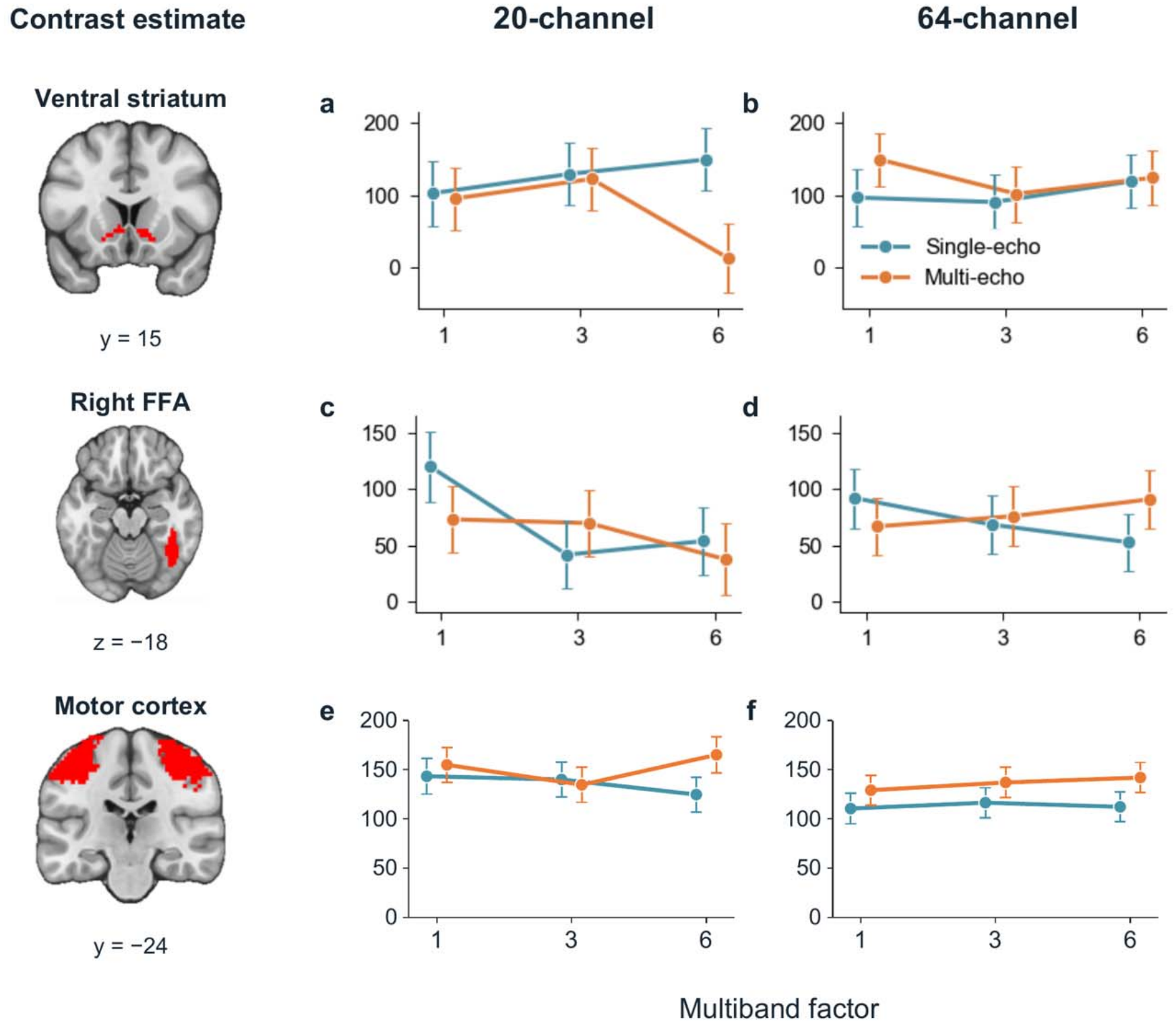
Task-evoked activation (beta estimates) by region of interest. Estimated marginal means (± SE) of globally scaled contrast estimates within each ROI, plotted as in Figure 5. (a, b) Ventral striatum, reward > loss contrast. (c, d) Right FFA, face > computer contrast. (e, f) Motor cortex, contralateral > ipsilateral hand responses, averaged across hemispheres. Despite the pronounced sequence-related differences in signal quality shown in Figures 3–5, sequence effects on beta estimates were nonsignificant in VS and right FFA. Motor estimates were higher with four echoes (p = .005), including after inverse-variance weighting (p = .001). Complementary z-statistic and inverse-variance-weighted analyses are reported in the Supplementary Results and Supplementary Figure S1.

Motor responses provided a third test in a cortical ROI (N = 38). Here, the multi-echo main effect was significant (F(1, 182.47) = 8.15, p = .005, partial η² = .043), with higher beta estimates for multi-echo sequences (Figure 6, panels e–f), whereas no other effect reached significance (all ps ≥ .113). When the same beta estimates were weighted by their inverse variance, the multi-echo effect remained significant (F(1, 181.73) = 10.84, p = .001; Supplementary Results). To test whether this cortical pattern generalized to another motor-related region, we compared motor cortex with bilateral cerebellum in a combined model including ROI as a factor. Beta estimates varied with echo scheme and ROI, with Multiband × Multi-echo and Head Coil × ROI interactions (Supplementary Figure S2). Taken together, the activation analyses indicate that the effects of sequence on response magnitude and statistical detectability differed across contrasts.

### 3.5. Sequence Effects on VS-Seeded PPI Estimates

Because acquisition parameters may also affect estimates from connectivity models even when activation magnitude remains stable, we next asked how they influenced VS-seeded PPI estimates. We examined two effects from the PPI model. The physiological seed regressor identified voxels whose time series covaried with the VS seed across the task. The reward × seed interaction contrast tested whether that relationship differed for reward relative to punishment. The physiological seed term was task-inclusive but not reward-specific and provided the primary acquisition-sensitivity analysis. The reward-modulated interaction term was examined exploratorily.

In the exploratory whole-brain analysis of 40 participants, the physiological seed z-statistics showed a Multiband × Multi-echo interaction in a 140-voxel cluster in the left ventral striatum (MNI centroid, −10, 12, −4 mm) that met the cluster-extent threshold (Figure 7). In both coil groups of the primary sample (N = 38), descriptive estimates of local VS connectivity were higher for multi-echo than for single-echo acquisitions at MB1 and MB3. The pattern reversed at MB6. Because the cluster was local to the seed region, this finding is better interpreted as sequence sensitivity in local VS seed-related estimates than as evidence for altered long-range corticostriatal coupling. The reward > punishment PPI term yielded no clusters at the reported threshold.

**Figure 7.**
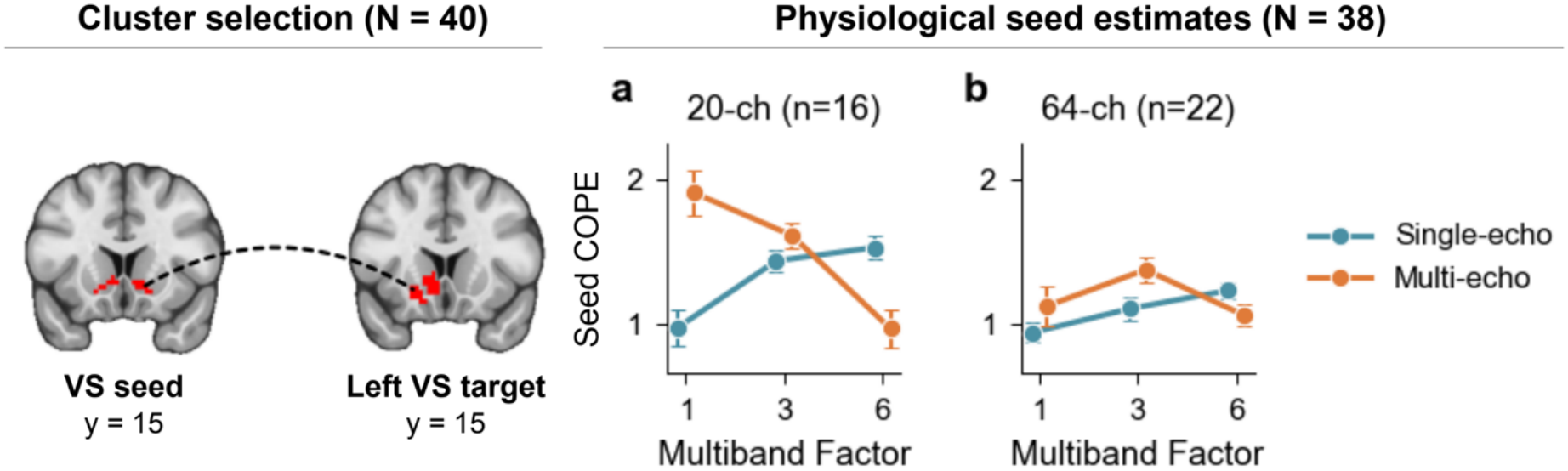
Connectivity between the ventral striatal (VS) seed and a local left VS cluster. The coronal slices (y = 15 mm) show the seed and the 140-voxel target (MNI centroid, −10, 12, −4 mm). The whole-brain Multiband × Multi-echo interaction for the physiological seed term (z-statistic 17, N = 40) met the cluster-extent criterion (voxelwise p < .05, minimum 78 voxels, cluster-level α = .00714). Panels (a) and (b) show descriptive estimated marginal means (± SE) for the seed coefficient (COPE 17) in the primary sample (N = 38) by multiband factor and echo scheme (single-echo, teal, and multi-echo, orange) for the 20-channel (n = 16) and 64-channel (n = 22) coils, respectively. These estimates illustrate the acquisition effects within the selected cluster and do not constitute an independent test of the interaction.

### 3.6. Impact of Echo-Time-Dependent Denoising

Because multi-echo data permit echo-time-dependent separation of BOLD and non-BOLD components, we next asked whether the benefit of TEDANA denoising depended on motion and multiband acceleration. Because these analyses examined data quality rather than task-evoked activation, we used a broader sample (N = 43; 25 with the 64-channel coil, 18 with the 20-channel coil) that included participants excluded from the primary analyses for incomplete task runs or excess head motion. For each multi-echo sequence, we quantified the change in model fit (ΔR²) after adding TEDANA-derived confounds and related that change to mean framewise displacement within the VS, right FFA, and motor cortex. For MB1 and MB3, motion was not associated with TEDANA benefit in any ROI (all |rs| < .16, all ps > .33). For MB6, however, greater motion predicted larger improvements in model fit in the VS (r = .35, p = .021), right FFA (r = .40, p = .008), and motor cortex (r = .47, p = .001). Thus, a motion-dependent TEDANA benefit emerged consistently only under the highest multiband acceleration. Because these ROIs were defined by task contrasts that are independent of head motion and of model fit, these correlations describe the motion–TEDANA relationship.

To determine whether this relationship extended beyond the predefined ROIs, we conducted exploratory whole-brain analyses. These maps illustrate the spatial distribution of the associations. For MB6ME4, motion was positively associated with ΔR² in a dorsolateral prefrontal cluster (Supplementary Figure S3). For MB1ME4, a left inferior parietal cluster showed a Head Coil × Motion interaction, in which greater motion predicted larger TEDANA benefit for the 20-channel coil and smaller benefit for the 64-channel coil (Supplementary Figure S4). A whole-brain comparison of MB6ME4 with MB1ME4 also identified one cluster centered near the amygdala in which the between-acquisition change in TEDANA benefit was negatively related to the change in motion (Figure 8). These exploratory results further indicate that TEDANA benefit depends on acquisition context and data quality rather than increasing uniformly across the brain. Because each of these clusters was defined by the same association it is plotted against, the accompanying scatterplots illustrate the direction and form of the voxelwise effects rather than provide independent estimates of their magnitude.

**Figure 8.**
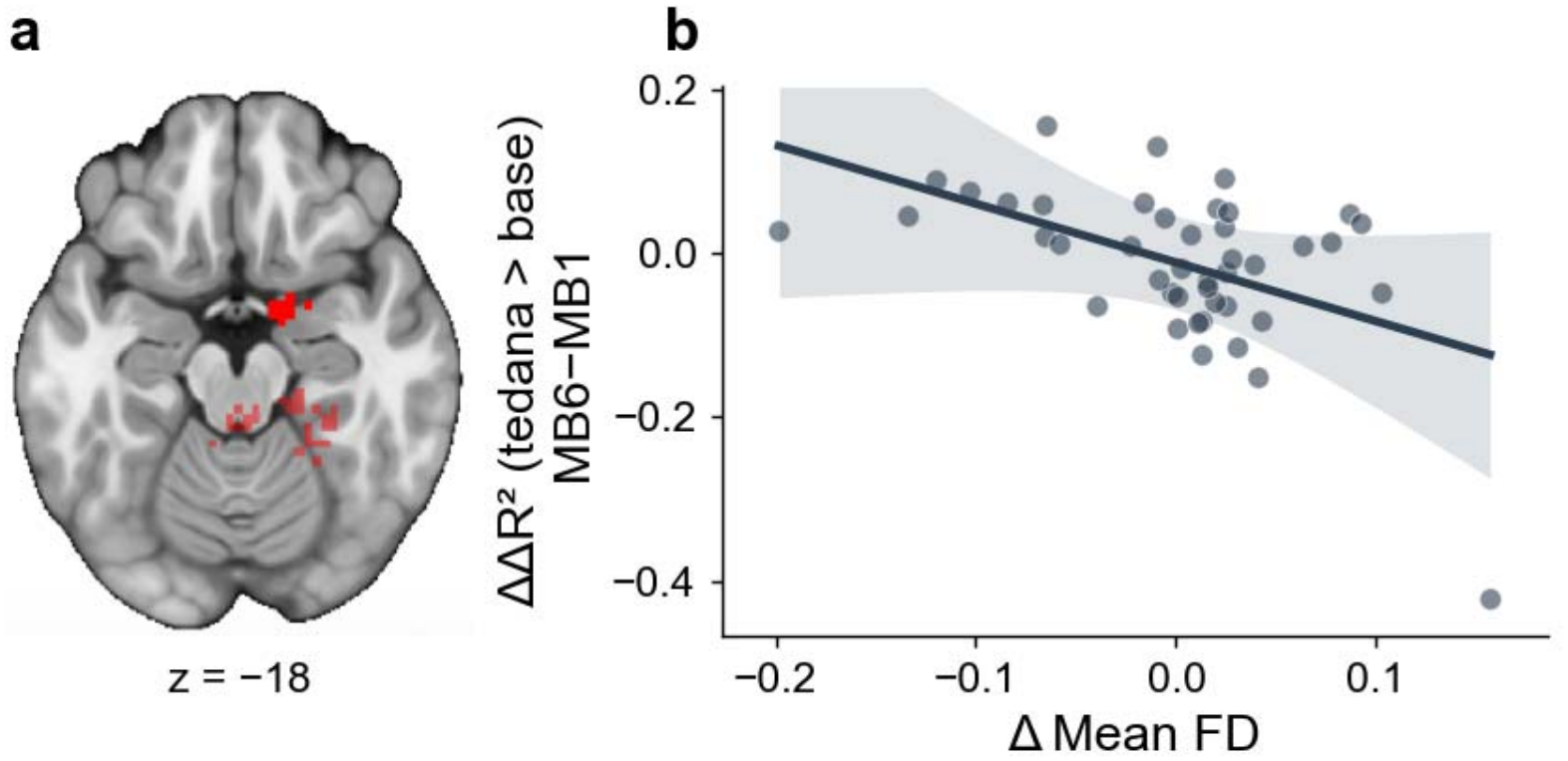
Relationship between differential TEDANA denoising benefit and differential motion across the MB6ME4 and MB1ME4 acquisitions. (a) Amygdala-adjacent cluster (red; axial slice, z = −18) identified by a whole-brain analysis testing the association between the between-acquisition change in mean framewise displacement (Δ mean FD = MB6ME4 − MB1ME4) and the corresponding change in TEDANA-related model fit (ΔΔR^2^ = ΔR^2^MB6ME4 − ΔR^2^MB1ME4). This exploratory map is shown for descriptive purposes only. (b) Values extracted from the cluster illustrate the negative voxelwise association: participants whose motion increased more at MB6 relative to MB1 showed a smaller relative TEDANA benefit. Because the cluster was defined using this same association, the scatterplot is descriptive. Shading has no confidence-level interpretation.

### 3.7. Exploratory Analyses: Testing Additional Sequences

Finally, we asked whether sequence configurations not represented in the primary 3 × 2 design might improve ventral-striatal reward responses. An additional sample of 14 participants contributed 82 of 84 possible observations across the original MB3, four-echo acquisition and five variants that introduced MB2, three echoes, or a 50-degree flip angle (Table 2). We compared reward-related VS activation across these six acquisitions using mixed-effects models.

The unweighted beta model converged, and Figure 9 shows its estimated marginal means descriptively. An inverse-variance weighted beta model showed no effect of acquisition (F(5, 64.34) = 1.04, p = .400). The corresponding z-statistic model did not converge and was therefore not interpreted. The modest sample limits the precision of these exploratory comparisons.

**Figure 9.**
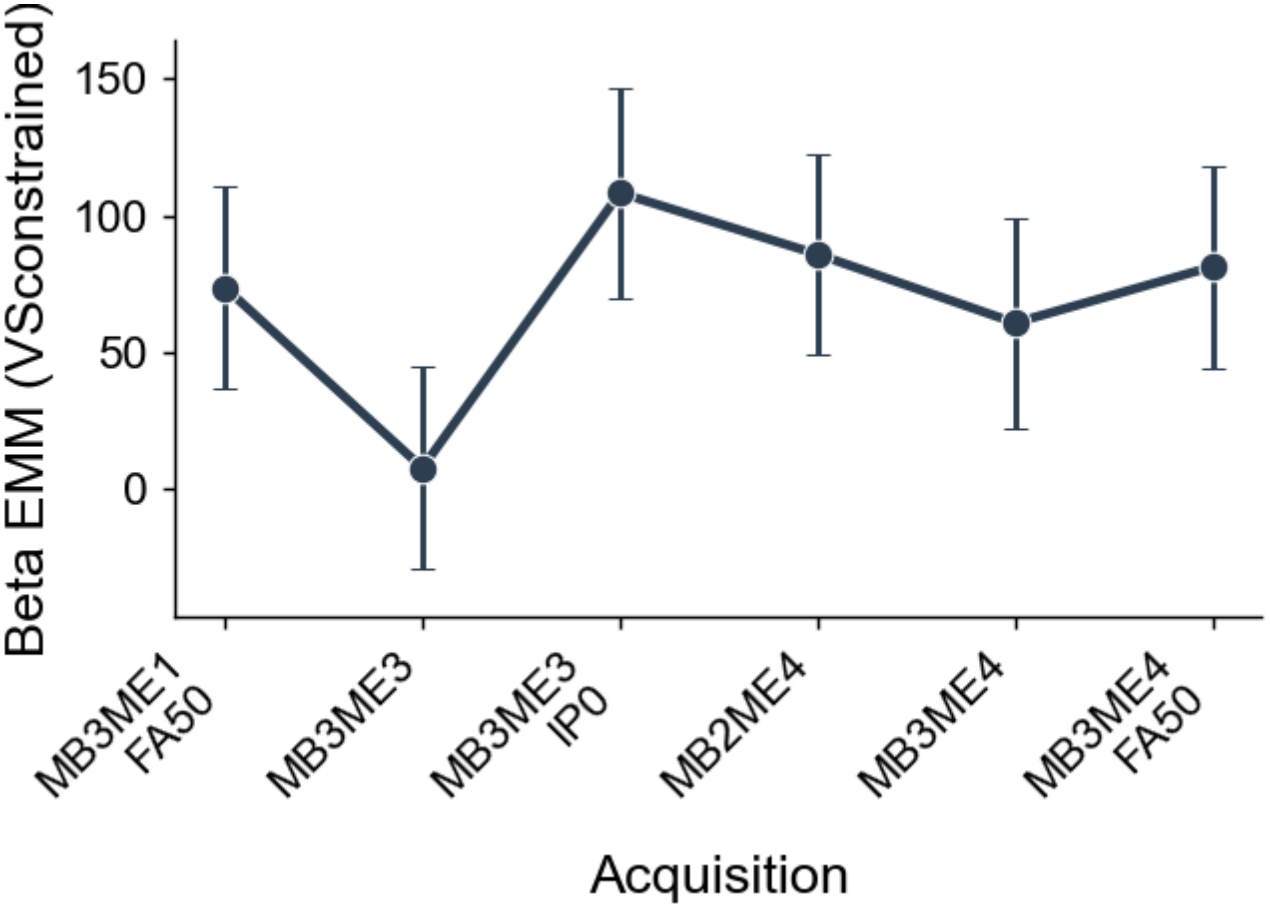
Ventral-striatal activation in the exploratory protocol cohort. Estimated marginal means (± SE) of ventral-striatal beta estimates for the reward > loss contrast across six exploratory acquisitions collected in an additional sample of 14 participants, tested outside the primary 3 (multiband) × 2 (echo scheme) design: the original MB3, four-echo acquisition and five variants introducing MB2, three echoes, or a 50° flip angle. The descriptive means reflect 82 observations, with 13 each for MB3ME3-IP0 and the MB3ME4 reference and 14 for each other acquisition.

## 4. Discussion

The present study shows that sequence performance depends on how performance is judged. Increasing multiband acceleration reduced whole-brain and regional tSNR, whereas multi-echo acquisition partly offset those losses at lower acceleration factors. Those effects also varied across regions and receiver coils. Yet pronounced differences in signal quality did not produce equally pronounced differences in response magnitude. Reward-related beta estimates in the ventral striatum and face-related estimates in fusiform cortex showed no significant sequence effects. Motor responses were larger with four echoes in both unweighted and weighted analyses, whereas ventral-striatal and motor z-statistics varied with acquisition. These findings provide practical guidance about when acquisition choices matter: aggressive acceleration was particularly costly for ventral-striatal tSNR, moderate acceleration offered a useful compromise for whole-brain coverage, and multi-echo benefits depended on acceleration and receiver coil. We synthesize these tradeoffs in a decision framework (Figure 10) that guides protocol selection according to anatomical targets, temporal requirements, participant constraints, and intended outcomes. This approach accords with broader evidence that acquisition benefits depend on the design, analysis, and criterion used to evaluate them (Demetriou et al., 2018; Mattoni et al., 2026).

**Figure 10.**
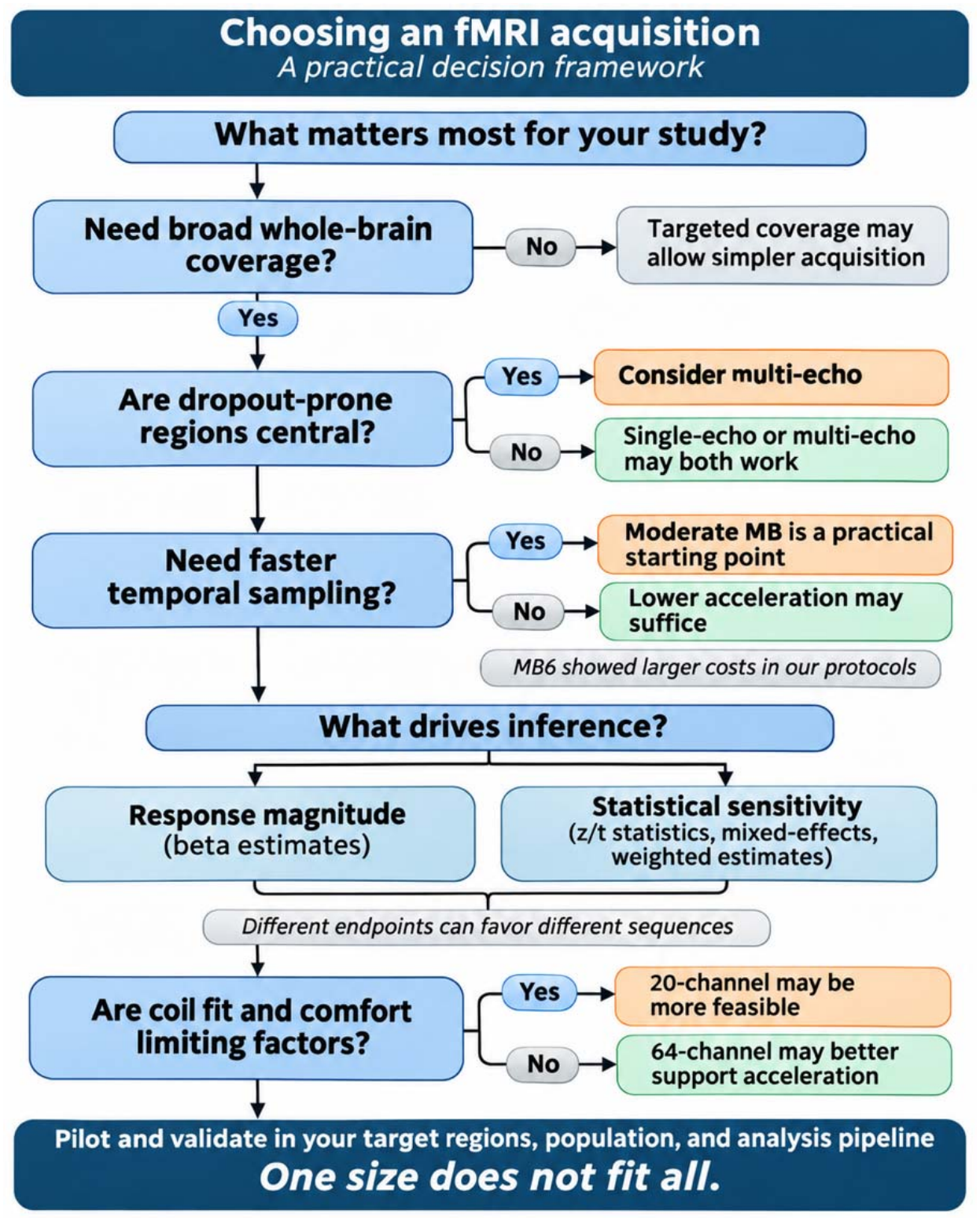
Practical decision framework for selecting an fMRI acquisition. Sequence selection begins with anatomical coverage and temporal sampling requirements. In the present study, multi-echo acquisitions improved common functional coverage in susceptibility-prone regions, particularly orbitofrontal and anterior temporal cortex. Moderate multiband acceleration (MB3) offered a practical compromise between temporal sampling and tSNR, whereas higher acceleration (MB6) incurred greater tSNR costs, particularly with the 20-channel coil. Investigators should also consider whether their group-level analyses incorporate uncertainty in first-level contrast estimates (e.g., FSL FLAME), because acquisition effects on response magnitude and statistical precision can diverge. These recommendations reflect the acquisition protocols tested here and should guide, rather than replace, empirical validation in the intended population, anatomical targets, and analysis pipeline. This figure was created with assistance from ChatGPT.

The strongest acquisition tradeoff involved multiband acceleration, which addressed a practical whole-brain problem by shortening TR while preserving inferior and cerebellar coverage. The resulting temporal sampling came with lower tSNR, however, and those losses were largest in the ventral striatum. That regional vulnerability is consistent with fMRI evidence that multiband acquisition can compromise detection of reward-related mesolimbic responses by increasing temporal noise in the center of the brain (Srirangarajan et al., 2021). TR necessarily covaried with acceleration. Although longer TR permits greater longitudinal recovery, its effect on tSNR depends on both the temporal mean and variability. Moreover, higher tSNR does not necessarily imply greater statistical efficiency over a fixed scan duration, because shorter TR provides more observations whose utility depends on the experimental design and temporal autocorrelation (Demetriou et al., 2018). Multiband acceleration therefore creates a genuine tradeoff: faster sampling supports whole-brain task designs, but aggressive acceleration can erode the temporal stability of the signals those designs are intended to measure.

The acceleration-related losses we observed provide the context for evaluating multi-echo acquisition. Multi-echo sampling addresses regional variation in T2* by combining information acquired at several echo times rather than relying on a single echo. That flexibility can improve BOLD sensitivity in susceptibility-prone regions, while echo-time dependence can help distinguish BOLD-like fluctuations from non-BOLD artifact (Kundu et al., 2012; Kundu et al., 2017; Posse et al., 1999). Four echoes improved common orbitofrontal coverage (94.6–95.0% vs. 72.1–73.9%) and relative baseline signal (Supplementary Section 2.7, Figures S5–S6). Neither establishes BOLD sensitivity. Multi-echo acquisition increased tSNR most clearly at lower and moderate multiband factors and showed its strongest sequence sensitivity in the ventral striatum. The same benefit was weaker elsewhere and narrowed substantially at MB6, demonstrating that additional echoes did not uniformly rescue the costs of higher slice acceleration. MB6ME4 also combined sixfold slice acceleration with twofold in-plane acceleration, whereas MB6ME1 used no in-plane acceleration (Table 1). This difference could contribute through geometry-factor (g-factor) noise amplification, although its contribution was not isolated here (Keil et al., 2013). Direct comparisons likewise suggest that multiband multi-echo acquisitions can improve sensitivity in medial, subcortical, and dropout-prone regions without dominating conventional multiband acquisitions everywhere (Fazal et al., 2023; Zhao et al., 2024). Multi-echo acquisition should also be distinguished from TEDANA-based nuisance regression. Here, motion was more strongly related to incremental variance explained at MB6, not uniformly across all multi-echo acquisitions. The multi-echo results therefore support conditional compensation rather than a simple rescue account.

This conditionality became most informative when acquisition effects were followed downstream from signal quality to scientific inference. Temporal stability describes the consistency of a voxel’s time series, but it does not determine the modeled response magnitude. The beta estimate captures that magnitude, whereas a z- or t-statistic also incorporates residual variance, temporal structure, and uncertainty. Those additional ingredients allow two sequences to yield similar beta estimates but different statistical detectability. In the ventral striatum, sequence effects emerged in z-statistics despite nonsignificant effects on beta estimates. The latter finding does not establish equivalence. In motor cortex, both outcomes varied with acquisition. The same divergence can extend to reliability. Multi-echo processing has improved parameter precision and reliability in some visual applications (Steel et al., 2022), yet a recent intensively sampled reward study from our group found that multi-echo denoising did not improve test–retest reliability or brain–behavior associations (Mattoni et al., 2026). Standardized statistics introduce another dependency because rapidly sampled fMRI requires adequate temporal autocorrelation modeling (Olszowy et al., 2019). Sequence evaluation must therefore follow the entire inferential chain—from temporal stability, to uncertainty, to detectability, to reliability—because a gain at one stage need not propagate to the next.

Receiver-coil effects provide a practical example of the same multidimensional tradeoff. A denser receiver array can improve cortical SNR and reduce acceleration-related noise amplification, making a 64-channel coil attractive for highly accelerated imaging (Keil et al., 2013). Here, coil differences were significant for whole-brain tSNR but not raw VS or FFA activation. Prior comparisons likewise show region- and task-dependent coil performance (Schmitt & Rieger, 2021). The 20-channel coil also offers a larger internal opening. That additional space can improve fit and tolerability for participants who cannot be scanned comfortably in the tighter array. For studies recruiting heterogeneous, aging, or clinical samples, that practical advantage can influence who is represented in the dataset. Coil selection should therefore balance acceleration performance against target anatomy, participant comfort, motion, and inclusivity. The nominally higher-performance coil is not necessarily the better coil for every participant or scientific question.

Comparing complete acquisition protocols limits what we can attribute to individual sequence parameters. Each protocol was an implementable acquisition package, so echo number covaried with in-plane acceleration, partial Fourier, TR, and echo-time structure. Those couplings prevent the observed differences from being attributed uniquely to any single parameter. Partial-Fourier acquisition, for example, can shorten the readout while changing reconstruction fidelity and Gibbs-ringing behavior (Lee et al., 2021). Partial-Fourier reconstruction may contribute to the observed smoothness differences, but these coupled parameters prevent us from isolating that mechanism. Other limitations concern particular analyses and generalizability. Receiver coil varied between participants, residual smoothness differences remained after equalization, and all data came from one scanner, task, and sequence family. Additional smoothing substantially reduced, but did not eliminate, sequence-dependent smoothness differences: the effect of echo scheme declined from partial η² = .93 to .34, and the effect of multiband factor declined from .71 to .23. Mean smoothness was therefore retained as a covariate in the downstream models.

The physiological seed effect was local to the ventral striatum, and statistics extracted from a cluster selected by the same whole-brain contrast — in both the PPI and the exploratory ΔR² analyses — describe that pattern rather than independently estimate its magnitude. Similarly, ordinary ΔR² increases when nuisance regressors are added, so those analyses quantify incremental variance explained rather than verified recovery of neural signal. Evidence that multi-echo denoising can mitigate task-correlated motion supports this narrower interpretation, but not a universal denoising advantage (Reddy et al., 2024). These limitations restrict causal claims about individual parameters while preserving the practical comparison of realistic acquisition strategies.

These interpretive boundaries point to an inference-first approach to sequence selection. That approach begins with the anatomical coverage and task timing the study requires, then considers the participant population, receiver-coil fit, expected motion, and primary outcome. For a whole-brain reward study with inferior and cerebellar coverage, some acceleration may be a practical way to avoid very long TRs. Within the tested protocols, MB3 provides a practical starting point for balancing temporal sampling and ventral-striatal tSNR, not an established optimum. The same logic applies to multi-echo acquisition: its additional cost may be justified when ventral or subcortical targets and non-BOLD contamination are central concerns, but it should not be assumed to improve raw effect magnitude or reliability. Pilot testing should therefore assess the intended outcome in the target regions and participant population. Future evaluations should compare complete protocols within participants and across fixed scan durations while reporting tSNR, beta magnitude, uncertainty, detectability, motion robustness, connectivity, and test–retest reliability. Such multidimensional benchmarking is more informative than maximizing any single global measure (Demetriou et al., 2018; Fazal et al., 2023; Mattoni et al., 2026; Reddy et al., 2024). For whole-brain corticostriatal reward fMRI, one size does not fit all: the appropriate sequence is the one that best supports the intended biological and statistical inference.

The authors declare no competing interests.

## Author contributions

David V. Smith. Conceptualization, methodology, investigation, formal analysis, software, visualization, supervision, project administration, funding acquisition, writing – original draft, writing – review & editing.

James B. Wyngaarden III and Cooper Sharp. Investigation, formal analysis, writing – review & editing.

Logan Dowdle, Johanna Jarcho, Ingrid Olson, Ben Inglis, Paul S. Morgan and Chris Rorden. Conceptualization, writing – review & editing.

Dominic S. Fareri. Conceptualization, methodology, investigation, supervision, project administration, writing – original draft, writing – review & editing.

## Acknowledgments

This work was supported, in part, by the National Institutes of Health (RF1-AG067011 to DVS). This research includes calculations carried out on HPC resources supported in part by the National Science Foundation through major research instrumentation grant number 1625061 and by the US Army Research Laboratory under contract number W911NF-16-2-0189. We thank Makayla Collins, Jeff Dennison, Ori Zaff, Avi Dachs, Daniel Sazhin, and Huiling Peng for assistance with data collection and analysis. We also thank Daniel Handwerker for consulting on neuroimaging multiband and multi-echo parameters. This manuscript is the result of funding in whole or in part by the NIH. As a result, it is subject to the NIH Public Access Policy. This means the NIH has the right to make the manuscript publicly available in PubMed Central (PMC) upon its official publication date. PSM is a member of the National Institute of Health Research Nottingham Biomedical Research Centre.

## Data & Code Availability

We plan to deposit the deidentified imaging data on OpenNeuro after initial submission and make them publicly available by acceptance. Task materials, analysis code, and aggregate results are available on GitHub (https://github.com/DVS-Lab/multiecho-pilot).

