## Supplementary Materials for "One size does not fit all: Characterizing the effects of multi-echo and multiband imaging on corticostriatal responses to reward"

### 1. Supplementary Methods

#### 1.1. Preprocessing with FMRIprep

Results included in this manuscript come from preprocessing performed using fMRIPrep 24.1.1 (Esteban et al., 2019), which is based on Nipype 1.8.6 (Gorgolewski et al., 2011). Below is the boilerplate text from fMRIprep with minimal edits for clarity and relevance. Field-map inputs varied across acquisitions; the boilerplate description of conventional phase-difference field maps should therefore be read together with the acquisition-specific MEDIC workflow described in Section 1.3.

##### 1.1.1. Preprocessing of B0 inhomogeneity mappings

One field map was available within the input BIDS structure for each participant. A B0 nonuniformity map, or field map, was estimated from phase-difference measurements obtained from two consecutive gradient-recalled echo acquisitions. The corresponding phase maps were unwrapped using PRELUDE in FSL.

##### 1.1.2. Anatomical data preprocessing

One T1-weighted image was available within the input BIDS dataset for each participant. The T1-weighted image was corrected for intensity nonuniformity using N4BiasFieldCorrection (Tustison et al., 2010), as distributed with ANTs 2.5.3 (Avants et al., 2008), and was used as the T1-weighted reference throughout the workflow. The T1-weighted reference was skull-stripped using a Nipype implementation of the antsBrainExtraction.sh workflow from ANTs, with OASIS30ANTs as the target template. Brain tissue segmentation of cerebrospinal fluid, white matter, and gray matter was performed on the brain-extracted T1-weighted image using FAST in FSL (Zhang et al., 2001). Volume-based spatial normalization to MNI152NLin6Asym and MNI152NLin2009cAsym standard spaces was performed through nonlinear registration using antsRegistration in ANTs 2.5.3, with brain-extracted versions of both the T1-weighted reference and the T1-weighted template. Templates were accessed using TemplateFlow 24.2.0 (Ciric et al., 2022). These included FSL’s MNI ICBM 152 nonlinear sixth-generation asymmetric average brain stereotaxic registration model (Evans et al., 2012) (TemplateFlow ID: MNI152NLin6Asym) and the ICBM 152 nonlinear asymmetric template, version 2009c (Fonov et al., 2009) (TemplateFlow ID: MNI152NLin2009cAsym).

##### 1.1.3. Functional data preprocessing

For each available BOLD run, a reference volume was generated using fMRIPrep’s custom methodology for use in head-motion correction. For multi-echo runs, the reference was generated from the shortest echo; for single-echo runs, it was generated from the single available echo. Head-motion parameters relative to the BOLD reference, including transformation matrices and six rotation and translation parameters, were estimated before spatiotemporal filtering using MCFLIRT (FSL; (Jenkinson et al., 2002)). The estimated field map was rigidly aligned to the target EPI reference, and the field coefficients were transformed into EPI space. The BOLD reference was then coregistered to the T1-weighted reference using mri_coreg followed by FLIRT with a boundary-based registration cost function and six degrees of freedom (Greve & Fischl, 2009; Jenkinson & Smith, 2001).

Several confounding time series were calculated from the preprocessed BOLD data, including framewise displacement, DVARS, and global signals from cerebrospinal fluid, white matter, and the whole brain. Framewise displacement was calculated using the formulations described in (Power et al., 2014) and (Jenkinson et al., 2002). Temporal and anatomical CompCor components were estimated following high-pass filtering with a 128-s discrete cosine basis (Behzadi et al., 2007). Temporal CompCor components were calculated from the 2% most variable voxels within the brain mask, whereas anatomical CompCor components were calculated within cerebrospinal-fluid, white-matter, and combined cerebrospinal-fluid and white-matter masks. For each decomposition, components were retained until they collectively explained 50% of the variance within the corresponding nuisance mask. Head-motion estimates and global signals were expanded to include their temporal derivatives and quadratic terms (Satterthwaite et al., 2013), and volumes exceeding 0.5 mm framewise displacement or 1.5 standardized DVARS were identified as motion outliers. Additional nuisance components were calculated from signal within a thin band of voxels surrounding the brain (Patriat et al., 2017). Head-motion correction, susceptibility-distortion correction, functional-to-anatomical coregistration, and transformation to standard space were combined into a single interpolation step using cubic B-spline interpolation.

Many internal operations of fMRIPrep used Nilearn 0.10.4 (Abraham et al., 2014), primarily within the functional-processing workflow.

#### 1.2. Echo-Time Dependent Denoising with TEDANA

Additionally, TE-dependence analysis was performed on input data to obtain additional confounds using the tedana workflow (DuPre et al., 2021). An initial mask was generated from the first echo using nilearn's compute_epi_mask function. An adaptive mask was then generated, in which each voxel's value reflects the number of echoes with 'good' data. A two-stage masking procedure was applied, in which a liberal mask (including voxels with good data in at least the first echo) was used for optimal combination, T2*/S0 estimation, and denoising, while a more conservative mask (restricted to voxels with good data in at least the first three echoes) was used for the component classification procedure. A monoexponential model was fit to the data at each voxel using nonlinear model fitting in order to estimate T2* and S0 maps, using T2*/S0 estimates from a log-linear fit as initial values. For each voxel, the value from the adaptive mask was used to determine which echoes would be used to estimate T2* and S0. In cases of model fit failure, T2*/S0 estimates from the log-linear fit were retained instead. Multi-echo data were then optimally combined using the T2* combination method (Posse et al., 1999). Principal component analysis based on the PCA component estimation with a Moving Average (stationary Gaussian) process (Li et al., 2007) was applied to the optimally combined data for dimensionality reduction. The following metrics were calculated: kappa, rho, countnoise, countsigFT2, countsigFS0, dice_FT2, dice_FS0, signal-noise_t, variance explained, normalized variance explained, d_table_score. Kappa (kappa) and Rho (rho) were calculated as measures of TE-dependence and TE-independence, respectively. A t-test was performed between the distributions of T2*-model F-statistics associated with clusters (i.e., signal) and non-cluster voxels (i.e., noise) to generate a t-statistic (metric signal-noise_z) and p-value (metric signal-noise_p) measuring relative association of the component to signal over noise. The number of significant voxels not from clusters was calculated for each component. Next, component selection was performed to identify BOLD (TE-dependent), non-BOLD (TE-independent), and uncertain (low-variance) components using the Kundu decision tree (v2.5; (Kundu et al., 2013)). This workflow used numpy (Walt et al., 2011), scipy (Virtanen et al., 2020), pandas (McKinney, 2010), scikit-learn (Pedregosa et al., 2011), nilearn, and nibabel (Brett et al., 2020). This workflow also used the Dice similarity index (Dice, 1945; Sorenson, 1948).

#### 1.3. Generation of B0 maps from phase data with MEDIC

We created acquisition-specific static B0 field maps from the phase information in each multi-echo functional MRI acquisition using the Multi-Echo DIstortion Correction algorithm implemented in Warpkit (MEDIC, version 0.1.1; (Van et al., 2026)). MEDIC estimates voxelwise B0 inhomogeneity by modeling MRI phase as a linear function of echo time (Jezzard & Balaban, 1995). Channel-specific phase offsets were removed using Multi-Channel Phase Combination using 3D Simultaneous estimation (MCPC-3D-S; (Eckstein et al., 2018)), and phase unwrapping was performed jointly across echoes using Rapid Open-source Minimum-spanning-tree phase unwrapping (ROMEO; (Dymerska et al., 2021)). The resulting phase data were fitted using magnitude-weighted least squares to generate off-resonance field maps in hertz. Although MEDIC can estimate time-varying field maps, we retained the first temporal volume as a static field map for each multi-echo acquisition. This map was used for susceptibility-distortion correction of the corresponding multi-echo run and, when applicable, the single-echo run acquired immediately afterward; remaining single-echo runs were corrected using conventional dual-echo gradient-echo field maps. All field maps were incorporated into the BIDS dataset and applied during fMRIPrep preprocessing.

### 2. Supplementary Results

#### 2.1. Z-statistics Activation Analyses

Because beta estimates capture response magnitude without incorporating within-run uncertainty, we asked whether sequence effects emerged more clearly in standardized activation estimates. We therefore analyzed z-statistics within the same ROIs using the mixed-effects framework reported in the main text, with smoothness as a covariate.

*Ventral Striatum*. Standardized reward-related activation estimates depended jointly on multiband factor and echo scheme. The model showed main effects of multiband (F(2, 185.49) = 4.19, p = .017, partial η² = .043) and multi-echo acquisition (F(1, 198.04) = 4.29, p = .040, partial η² = .021), together with a Multiband × Multi-echo interaction (F(2, 179.07) = 4.37, p = .014, partial η² = .046). Descriptively, the multi-echo advantage was larger at lower multiband factors, although no other model term was significant (all Fs ≤ 2.78, all ps ≥ .097). This sequence dependence in z-statistics, despite stable beta estimates, suggests that acquisition parameters affected the precision of ventral-striatal reward estimates more than their raw magnitude.

*Right FFA*. Face-related z-statistics showed no significant effects of head coil, multiband factor, echo scheme, or their interactions (all Fs ≤ 2.49, all ps ≥ .086). This null pattern matched the raw beta analysis in the main text.

*Motor Cortex*. Motor-related z-statistics increased with multiband factor (F(2, 180.10) = 52.36, p < .001, partial η² = .368). This increase differed by head coil (Head Coil × Multiband, F(2, 179.26) = 3.78, p = .025, partial η² = .040). All other terms had p ≥ .270 (Supplementary Figure S1).

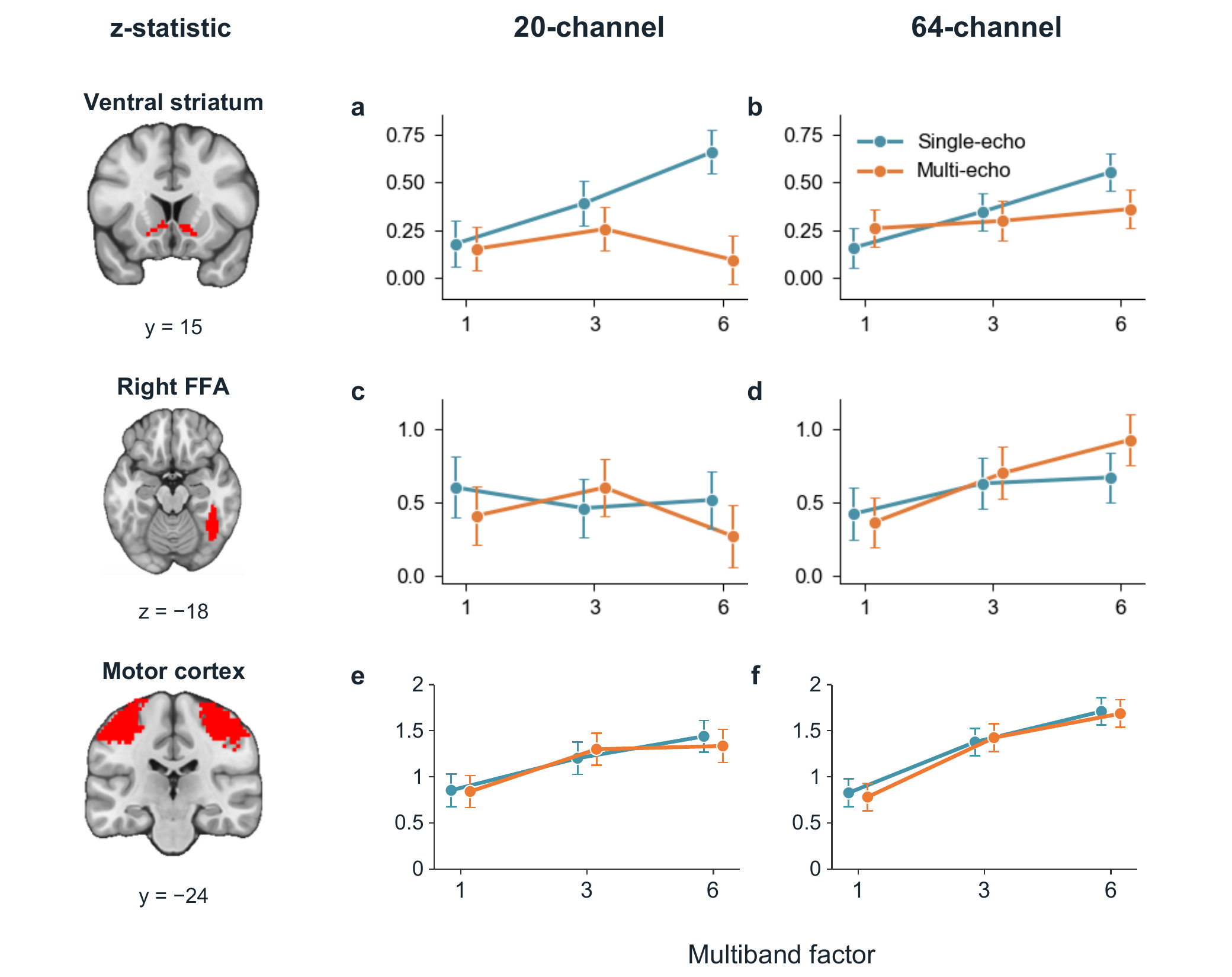

**Supplementary Figure S1. Task-evoked activation (z-statistics) by region of interest.** Estimated marginal means (± SE) of z-statistic activation estimates within each functional ROI (brain insets at left; see main-text Figure 2 for ROI definitions and coordinates), as a function of multiband factor, echo scheme (single-echo, teal; multi-echo, orange), and head coil (20-channel, n = 16, left column; 64-channel, n = 22, right column). (a, b) Ventral striatum, reward > loss contrast. (c, d) Right FFA, face > computer contrast. (e, f) Motor cortex, contralateral > ipsilateral hand response, averaged across hemispheres. Ventral-striatal z-statistics depended jointly on multiband factor and echo scheme (Multiband × Multi-echo interaction, F(2, 179.07) = 4.37, p = .014), with the multi-echo advantage largest at lower multiband factors, and motor-cortex z-statistics varied with multiband factor (p < .001) and showed a Head Coil × Multiband interaction (p = .025). Right FFA activation showed no significant sequence effects, matching the raw beta analysis. Full statistics are reported in Section 2.1.

#### 2.2. Inverse-Variance Weighted Activation Analyses

To test whether sequence effects were robust to differences in the precision of the first-level estimates, we fit complementary inverse-variance-weighted mixed-effects models using the reciprocal of each observation’s ROI-averaged contrast variance (VARCOPE) as its weight (Mumford & Nichols, 2009). This approach parallels variance-weighted higher-level fMRI analyses, in which contrast estimates with greater first-level uncertainty contribute less to group inference than more precisely estimated contrasts. For bilateral motor cortex, we averaged the two hemisphere VARCOPEs as a precision proxy. To limit the influence of observations with exceptionally small varcopes and correspondingly large weights, weights were capped at the 99th percentile and rescaled to have a mean of 1.

Ventral Striatum. The weighted model reproduced the null beta result: no effects of head coil, multiband factor, echo scheme, or their interactions were significant (all Fs ≤ 2.29, all ps ≥ .132).

Right FFA. The weighted face-response model likewise showed no significant sequence effects (all Fs ≤ 1.22, all ps ≥ .299).

Motor Cortex. The weighted motor-response model confirmed the multi-echo effect observed in the unweighted analysis. Multi-echo acquisition significantly increased weighted beta estimates (F(1, 181.73) = 10.84, p = .001), whereas no other effect was significant (all ps ≥ .242). This result provides converging evidence for a selective multi-echo advantage in motor-response magnitude.

#### 2.3. Motor Cortex vs. Cerebellum Comparison

To determine whether the motor-cortex pattern generalized to another motor-related region, we compared motor cortex with bilateral cerebellum. For cerebellum, we used model 2 contrast 3 directly in the left hemisphere and reversed its sign in the right, then averaged the ipsilateral > contralateral responses. For both regions, we applied the same signs to z-statistics and left variances unchanged. The combined model included head coil, multiband factor, echo scheme, and ROI, with smoothness as a covariate and participant as a random intercept.

*Beta Analysis*. The combined model showed effects of echo scheme (F(1, 401.07) = 5.73, p = .017, partial η² = .014) and ROI (F(1, 395.05) = 45.73, p < .001, partial η² = .104), as well as Multiband × Multi-echo (F(2, 395.07) = 3.63, p = .027, partial η² = .018) and Head Coil × ROI interactions (F(1, 395.05) = 6.45, p = .011, partial η² = .016). All other terms had p ≥ .194.

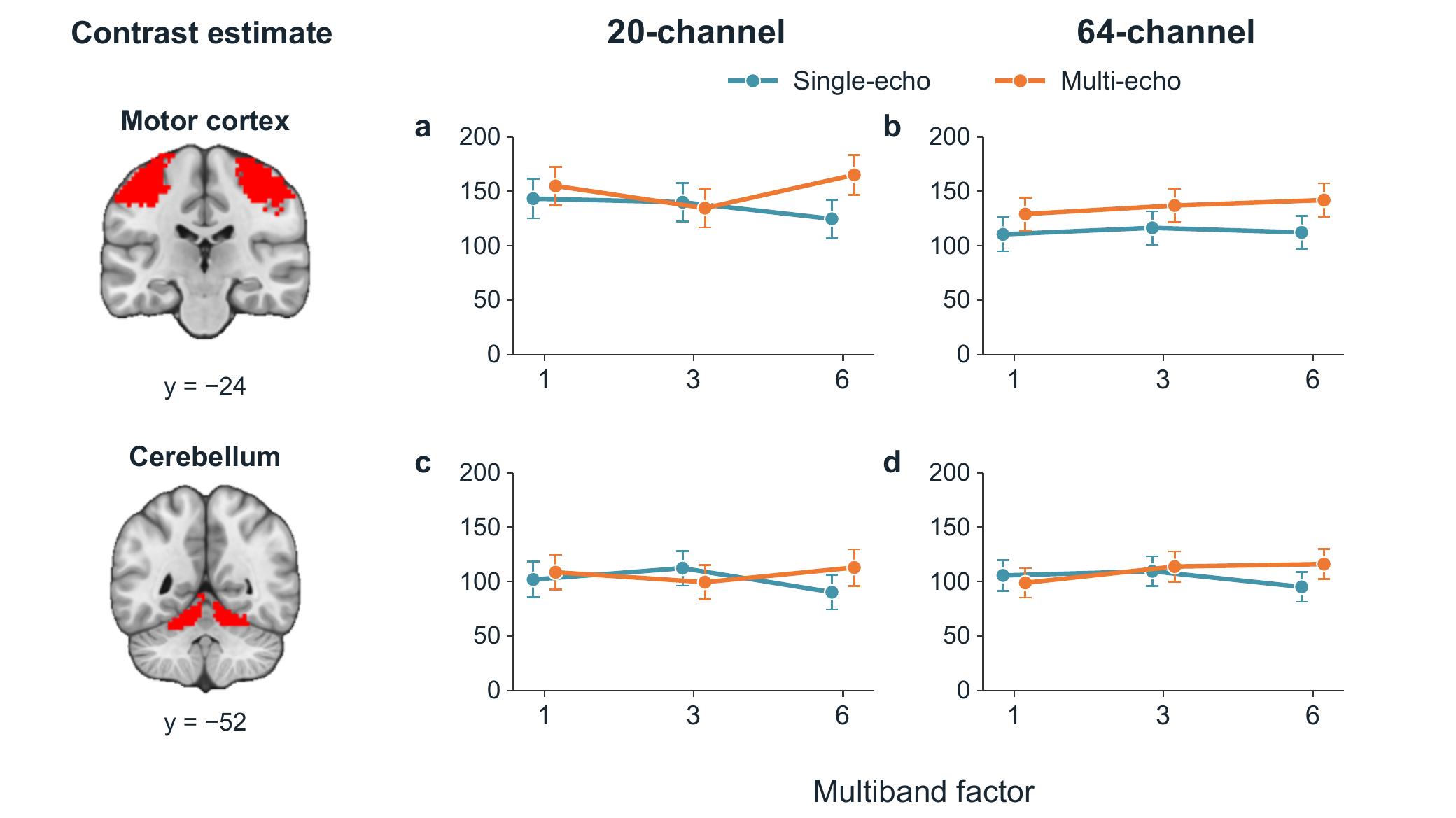

**Supplementary Figure S2. Task-evoked activation (beta estimates), motor cortex vs. cerebellum.** Estimated marginal means (± SE) from separate ROI models of globally scaled first-level contrast estimates within motor cortex (a, b; N = 38) and bilateral cerebellum (c, d; N = 38), as a function of multiband factor, echo scheme (single-echo, teal; multi-echo, orange), and head coil (20-channel, left column; 64-channel, right column). Brain insets at left show each ROI (motor cortex, y = −24; cerebellum, y = −52). The combined model showed effects of echo scheme (p = .017) and ROI (p < .001), along with Multiband × Multi-echo (p = .027) and Head Coil × ROI (p = .011) interactions.

*Z-Statistic Analysis*. The combined model showed effects of multiband factor (F(2, 396.76) = 76.09, p < .001, partial η² = .277) and ROI (F(1, 395.04) = 189.40, p < .001, partial η² = .324), as well as Head Coil × Multiband (F(2, 395.39) = 5.43, p = .005, partial η² = .027) and Multiband × ROI interactions (F(2, 395.04) = 4.58, p = .011, partial η² = .023). All other terms had p ≥ .254.

#### 2.4. Connectivity Analyses Based on Z-Statistics

To determine whether sequence effects on connectivity were more evident after accounting for within-run uncertainty, we conducted exploratory whole-brain 3dLMEr analyses of 240 z-statistic maps per model (40 participants × six acquisitions, before the final exclusions for the primary ROI analyses) for the physiological seed and reward-modulated interaction terms, using the thresholding procedure described in the main text.

*Primary Physiological Seed Term*. The physiological-seed z-statistic analysis identified a 140-voxel cluster in the left ventral striatum near the VS seed. The Multiband × Multi-echo interaction met the 78-voxel cluster-extent threshold. Main-text Figure 7 shows descriptive estimates of the physiological seed coefficient from the primary sample (N = 38).

*Exploratory Reward-Modulated Term*. The reward > punishment PPI z-statistic analysis yielded no clusters at the reported threshold.

#### 2.5. TEDANA Denoising Efficacy: Full Results

To determine whether TEDANA benefit depended on motion and acquisition, we computed the change in model fit after adding TEDANA-derived confounds (ΔR²). For each multi-echo acquisition (MB1ME4, MB3ME4, and MB6ME4), the whole-brain design specified ΔR² as a function of mean framewise displacement, head coil, their interaction, and smoothness.

*ROI Analyses*. For MB1ME4, motion was not associated with ΔR² in the VS (r = .09, p = .585), right FFA (r = .13, p = .392), or motor cortex (r = −.003, p = .986). The MB3ME4 sequence showed the same null pattern in the VS (r = .15, p = .333), right FFA (r = −.03, p = .836), and motor cortex (r = .14, p = .363). For MB6ME4, by contrast, greater motion predicted larger TEDANA-related improvements in the VS (r = .35, p = .021), right FFA (r = .40, p = .008), and motor cortex (r = .47, p = .001). The ROI results therefore localized a consistent motion-dependent denoising benefit to the highest multiband factor. Because these ROIs were defined by task contrasts that are independent of head motion and of model fit, these correlations describe the motion–TEDANA relationship.

*Whole-Brain Analyses*. We examined exploratory randomise maps beyond the predefined ROIs and report these patterns descriptively, without a claim of corrected significance. In MB6ME4 data, a dorsolateral prefrontal cluster showed a strong positive association between motion and ΔR² (Supplementary Figure S3). In MB1ME4 data, a left inferior parietal cluster showed a Head Coil × Motion interaction, in which greater motion predicted larger TEDANA benefit for the 20-channel coil and smaller benefit for the 64-channel coil (Supplementary Figure S4). Correlations computed within these clusters are not reported, because each cluster was selected on the same association and such estimates would be biased upward.

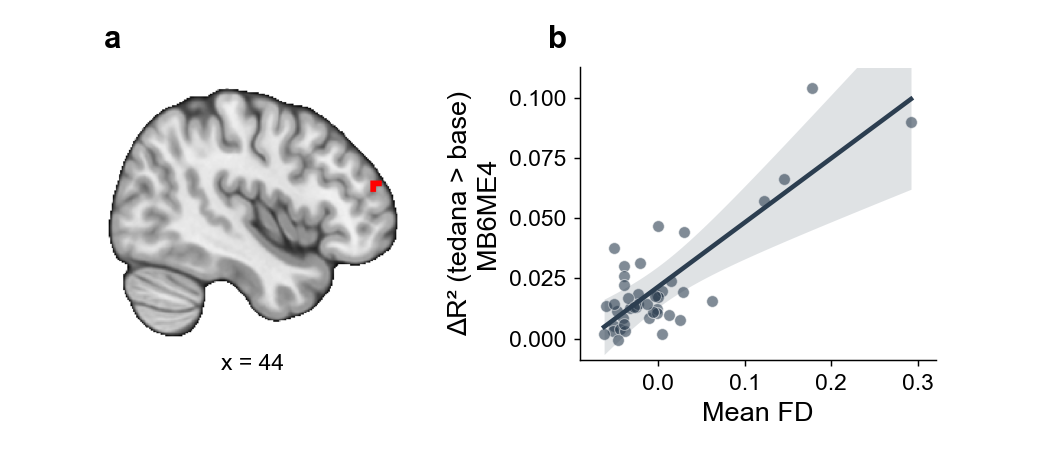

**Supplementary Figure S3. TEDANA denoising benefit vs. motion, dorsolateral prefrontal cortex cluster (MB6).** (a) The sagittal slice (x = 44) shows the cluster in red on the exploratory randomise map. The map is descriptive. (b) Association between mean framewise displacement (FD) and TEDANA-related change in model fit (ΔR², denoised vs. base model) within the cluster, for the MB6, four-echo acquisition (n = 43). Greater motion was associated with larger TEDANA-related improvement in model fit, extending the ROI-level finding in the main text to an exploratory whole-brain cluster. Shading has no confidence-level interpretation. Because the cluster was defined by this same association in the whole-brain analysis, the plotted relationship is descriptive and is not an independent estimate of its strength.

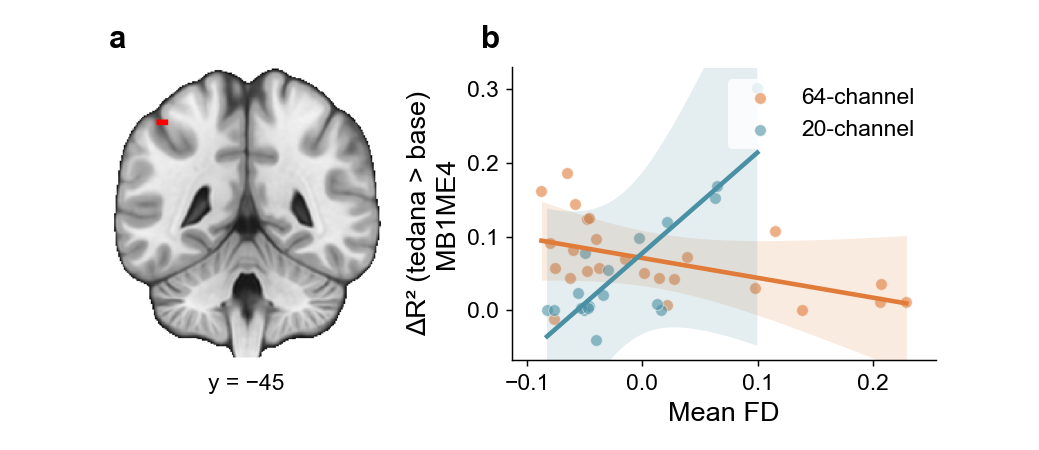

**Supplementary Figure S4. TEDANA denoising benefit vs. motion × head coil, left inferior parietal cluster (MB1).** (a) The coronal slice (y = −45) shows the cluster in red on the exploratory randomise map. The map is descriptive. (b) Association between mean FD and ΔR² within the cluster for the MB1, four-echo acquisition, separately for the 64-channel (orange, n = 25) and 20-channel (teal, n = 18) coils. A Head Coil × Motion interaction was evident: greater motion predicted larger TEDANA benefit for the 20-channel coil but smaller benefit for the 64-channel coil. Shading has no confidence-level interpretation. As in Supplementary Figure S3, the cluster was defined by this same interaction, so the plotted relationships are descriptive rather than independent estimates.

*Acquisition Contrasts*. Pairwise ROI comparisons related changes in TEDANA benefit (ΔR²) to changes in motion for MB3−MB1 and MB6−MB3. Neither comparison yielded a significant association in any ROI (all |rs| < .24, all ps > .12), suggesting that absolute motion within an acquisition was more informative than incremental motion changes between adjacent acceleration levels. The exploratory whole-brain map for MB6ME4 versus MB1ME4 showed a cluster centered near the amygdala in which differential TEDANA benefit was negatively associated with differential motion (main text Figure 8).

#### 2.6. Exploratory Protocol Activation Analyses

To test sequence configurations outside the primary design, we compared six acquisitions in an additional sample of 14 participants (82 of 84 possible observations). The unweighted ventral-striatal beta model converged, and its estimated marginal means are shown descriptively in main-text Figure 9. An inverse-variance weighted beta model showed no acquisition effect (F(5, 64.34) = 1.04, p = .400). The z-statistic model did not converge and was therefore not interpreted.

#### 2.7. Orbitofrontal Coverage and Signal

Using first-level FEAT masks and mean functional images from the 38 participants who completed all six protocols, we summarized coverage and signal in the Harvard–Oxford frontal orbital cortex parcel. Across the three multiband factors, 94.6–95.0% of orbitofrontal voxels were covered in all 38 participants with four echoes, compared with 72.1–73.9% with a single echo. Mean signal within the valid voxels was 0.96–0.98 times the within-run cerebral white matter median for the four-echo protocols and 0.71–0.73 for the single-echo protocols.

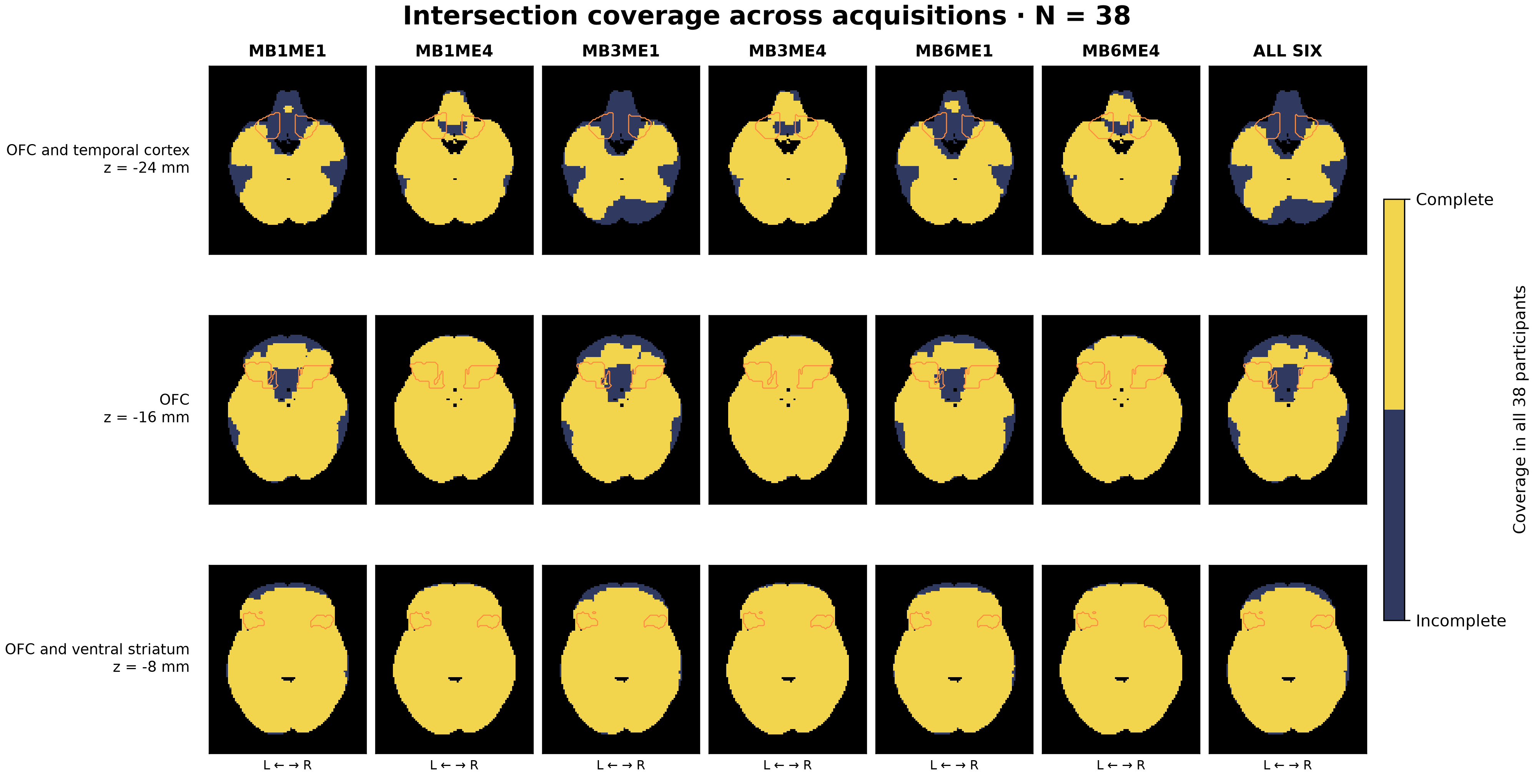

**Supplementary Figure S5. Intersection coverage across acquisitions.** Yellow indicates voxels included in all 38 first-level FEAT masks for a sequence. Blue indicates voxels missing from at least one mask. The final column requires all 228 runs. Orange contours outline the Harvard–Oxford frontal orbital cortex at MNI z = −24, −16 and −8 mm.

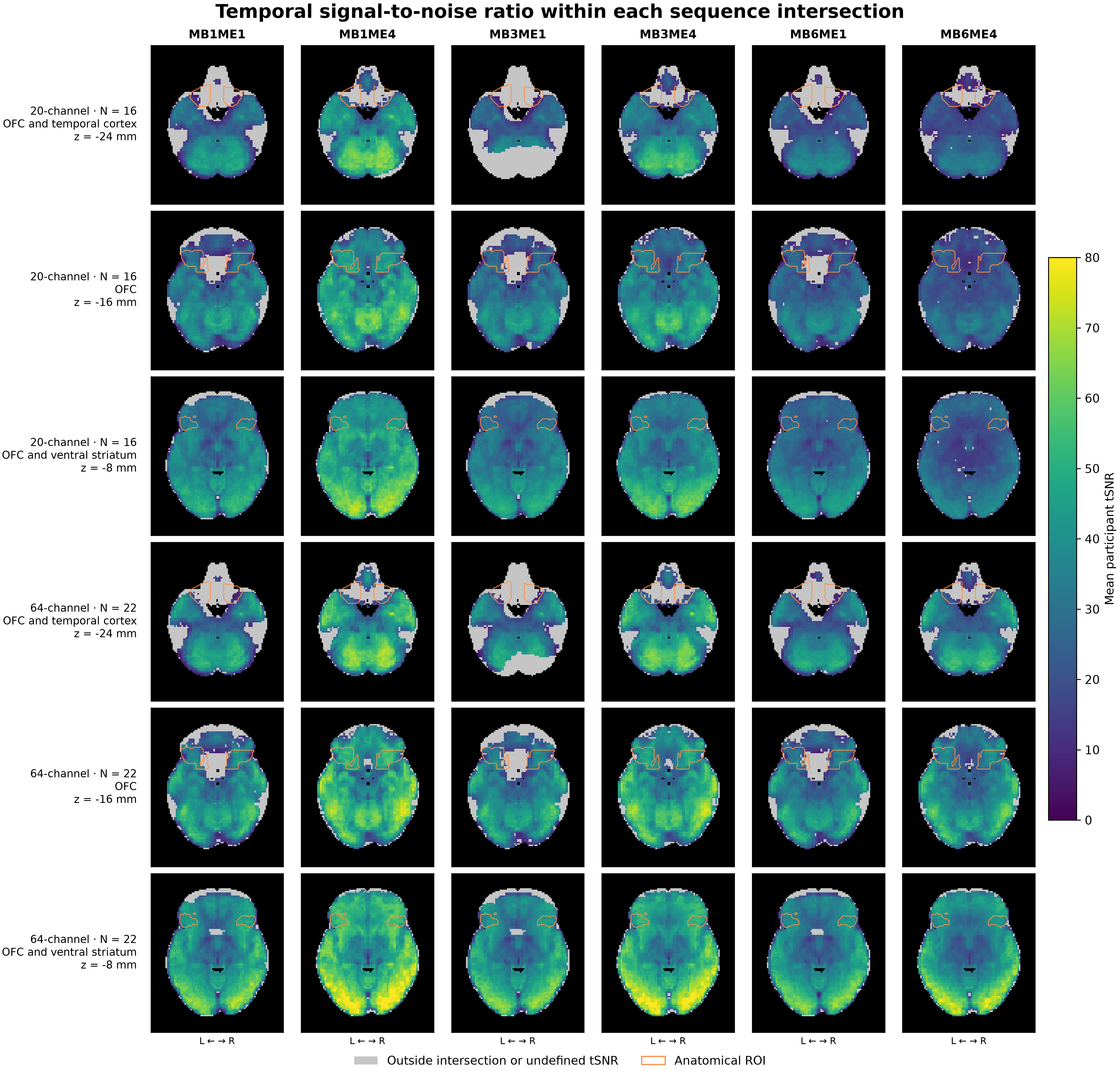

**Supplementary Figure S6. Temporal signal-to-noise ratio by acquisition and head coil.** We calculated each participant’s temporal mean divided by the sample standard deviation from unsmoothed fMRIPrep data (optimally combined for four echoes) and averaged the maps within coil groups (20-channel, n = 16 and 64-channel, n = 22). Both groups use the corresponding all-38 intersection in Figure S5. Voxel sets can differ across sequences. Gray marks excluded or undefined voxels and purple indicates low tSNR (common scale, 0–80). Orange contours outline orbitofrontal cortex.

Virtanen, P., Gommers, R., Oliphant, T. E., Haberland, M., Reddy, T., Cournapeau, D., Burovski, E., Peterson, P., Weckesser, W., Bright, J., van der Walt, S. J., Brett, M., Wilson, J., Millman, K. J., Mayorov, N., Nelson, A. R. J., Jones, E., Kern, R., Larson, E., Carey, C. J., Polat, İ., Feng, Y., Moore, E. W., VanderPlas, J., Laxalde, D., Perktold, J., Cimrman, R., Henriksen, I., Quintero, E. A., Harris, C. R., Archibald, A. M., Ribeiro, A. H., Pedregosa, F., van Mulbregt, P., Vijaykumar, A., Bardelli, A. P., Rothberg, A., Hilboll, A., Kloeckner, A., Scopatz, A., Lee, A., Rokem, A., Woods, C. N., Fulton, C., Masson, C., Häggström, C., Fitzgerald, C., Nicholson, D. A., Hagen, D. R., Pasechnik, D. V., Olivetti, E., Martin, E., Wieser, E., Silva, F., Lenders, F., Wilhelm, F., Young, G., Price, G. A., Ingold, G.-L., Allen, G. E., Lee, G. R., Audren, H., Probst, I., Dietrich, J. P., Silterra, J., Webber, J. T., Slavič, J., Nothman, J., Buchner, J., Kulick, J., Schönberger, J. L., de Miranda Cardoso, J. V., Reimer, J., Harrington, J., Rodríguez, J. L. C., Nunez-Iglesias, J., Kuczynski, J., Tritz, K., Thoma, M., Newville, M., Kümmerer, M., Bolingbroke, M., Tartre, M., Pak, M., Smith, N. J., Nowaczyk, N., Shebanov, N., Pavlyk, O., Brodtkorb, P. A., Lee, P., McGibbon, R. T., Feldbauer, R., Lewis, S., Tygier, S., Sievert, S., Vigna, S., Peterson, S., More, S., Pudlik, T., Oshima, T., Pingel, T. J., Robitaille, T. P., Spura, T., Jones, T. R., Cera, T., Leslie, T., Zito, T., Krauss, T., Upadhyay, U., Halchenko, Y. O., Vázquez-Baeza, Y., & SciPy, C. (2020). SciPy 1.0: fundamental algorithms for scientific computing in Python. *Nature methods, 17*(3), 261-272. doi:10.1038/s41592-019-0686-2

Walt, S. v. d., Colbert, S. C., & Varoquaux, G. (2011). The NumPy Array: A Structure for Efficient Numerical Computation. *Computing in Science & Engineering, 13*(2), 22-30. doi:10.1109/MCSE.2011.37

Zhang, Y. Y., Brady, M., & Smith, S. (2001). Segmentation of brain MR images through a hidden Markov random field model and the expectation-maximization algorithm. *Ieee Transactions on Medical Imaging, 20*(1), 45-57. doi:Doi 10.1109/42.906424
